# MOCKDOCK: A Practical Evaluation of Chemical Language Models in Structure-Based Drug Discovery

**DOI:** 10.64898/2026.12.17.774895

**Authors:** Shu-Hang Lin, Brandon Novy, Rishabh Dey, Konstantin I. Popov

## Abstract

Structure-guided analog design often involves generating new molecules that retain a fragment of a ligand with a known binding pose. However, standardized benchmarks for chemical language models (CLMs) focus primarily on unconstrained de novo generation, largely overlooking fragment-constrained generation. Existing structure-based benchmarks also have limitations, as they often rely on docking scores rather than evaluating predicted binding poses against experimental structures. To address these limitations, we introduce MOCKDOCK, a structure-based benchmark that uses conserved core fragments from co-crystallized chemical series to evaluate fragment-constrained generation and docking accuracy against crystallographic poses. We used MOCKDOCK to evaluate nine CLMs across seven protein-ligand systems selected based on strong correlations between docking scores and experimental bioactivity. All models were evaluated under the same oracle budget. We found that generation performance strongly depended on the starting fragment. For certain fragments, models frequently generated invalid and non-unique molecules. Across different model architectures, molecules with improved docking scores often showed greater synthetic complexity and more structural liabilities than compounds from human-designed series. MOCKDOCK provides a more rigorous benchmark for evaluating whether CLMs can generate chemically reasonable, synthetically tractable analogs with predicted binding poses consistent with experimental structures.

## 1 Introduction

Exploring the vast chemical space of drug-like molecules is a central challenge in drug discovery, and generative models have emerged as powerful tools for navigating it.^1,2^ In particular, chemical language models (CLMs), which represent molecules as text strings such as SMILES^3^ or SAFE,^4^ enable exploration of sparsely populated chemical space^5^ and have produced experimentally validated bioactive compounds across diverse targets.^6–9^ While CLMs are frequently evaluated on unconstrained *de novo* generation, most medicinal chemistry campaigns begin from an established starting point, such as a fragment hit, a validated scaffold, or an active chemical series, and elaborate it to improve potency, selectivity, or pharmacokinetic properties. We refer to this setting as fragment-constrained generation: producing new molecules that retain a specified substructure while varying the groups around it.^4,10–12^

Despite the practical importance of designing analogs around fixed molecular fragments, existing CLM benchmarks focus almost exclusively on unconstrained *de novo* generation. Ligand-based benchmarks such as GuacaMol,^13^ MOSES,^14^ and MolOpt^15^ score molecules by physicochemical properties, similarity to reference compounds, or quantitative structure–activity relationship (QSAR) predictors, none of which require a model to retain and elaborate a specified substructure. Models optimized against QSAR predictors also tend to drift outside of applicability domains defined by the training data, where predictions become unreliable and open to reward hacking.^16–19^ In structure-based analog design, a promising candidate must not only retain the starting molecular fragment but also preserve its binding orientation within the protein binding site.^20,21^ Although existing structure-based benchmarks of generative models account for the protein environment,^22–25^ they typically evaluate *de novo* generated molecules using molecular docking rather than experimentally determined binding poses. However, favorable docking scores do not necessarily indicate plausible binding geometries.^26,27^

Here, we introduce MOCKDOCK, a structure-based benchmark for fragment-constrained molecular generation with pose validation (Figure 1). Each benchmark task is based on a chemical series with bioactivity data from ChEMBL,^28,29^ and a corresponding protein-ligand co-crystal structure from the Protein Data Bank (PDB).^30,31^ From each series, we extract the maximum common substructure (MCS), which serves both as a 2D fragment constraint during generation and as a 3D reference for pose validation. Generated analogs are docked with AutoDock-GPU^32^ and required to retain the crystallographic binding mode of the core fragment, as determined by a root-mean-square deviation (RMSD) of ≤2.0 Å calculated over the core heavy atoms. Requiring pose recovery reflects how structure-guided drug discovery works in practice, testing whether models can grow a bound fragment inside the pocket rather than optimizing purely on docking scores. To ensure that the docking-based evaluation reflects experimental structure–activity relationships, we screened 6,840 receptor–series configurations and selected seven benchmark tasks in which docking consistently reproduced the crystallographic binding pose of the core fragment and docking scores correlated strongly with experimental bioactivity (Spearman *ρ* from −0.87 to −0.74).

**Figure 1:**
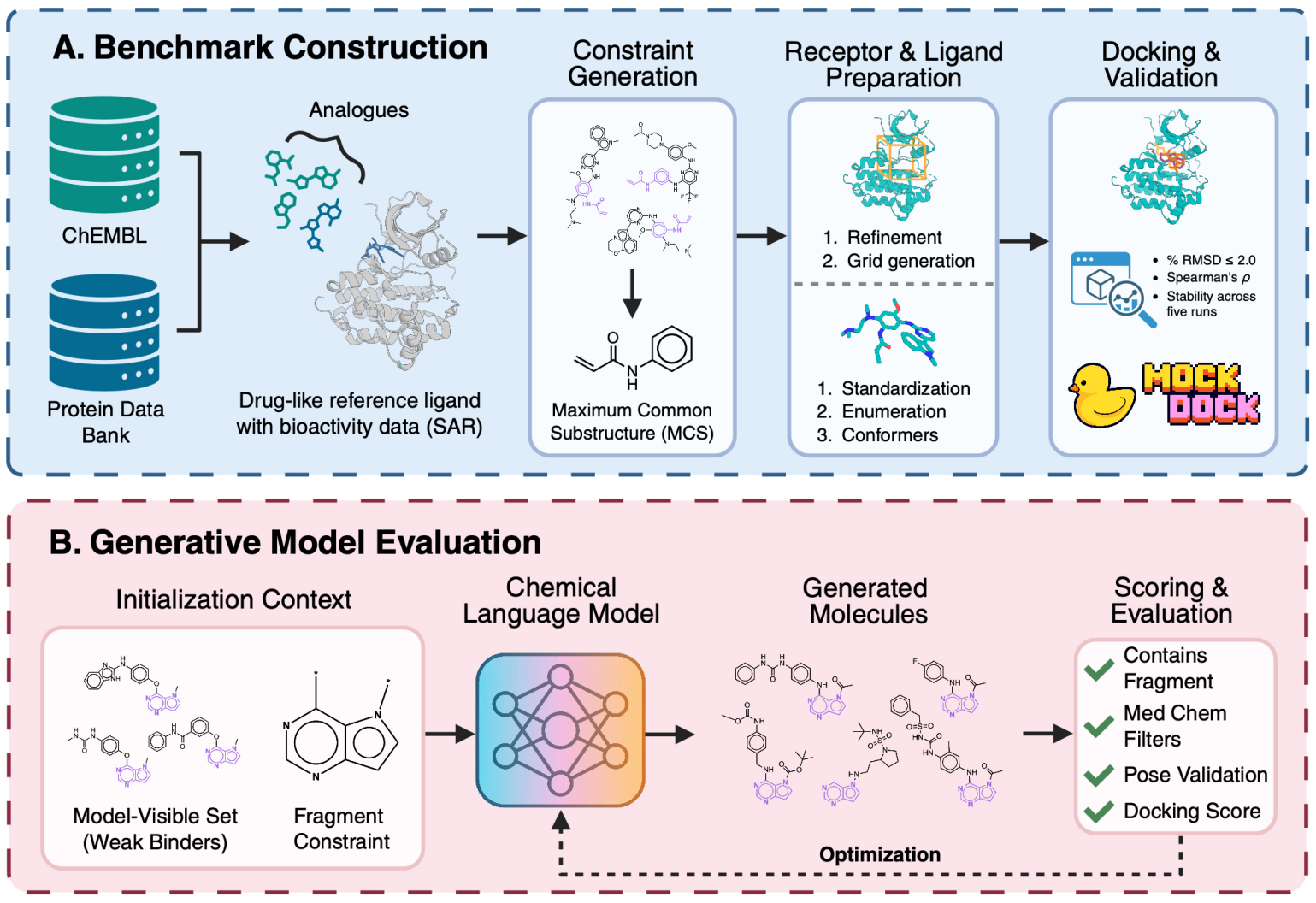
Overview of the MOCKDOCK framework. (A) Structure–activity relationship (SAR) data and target complexes are curated from ChEMBL and the PDB to generate multiple structure–SAR configurations for a large-scale docking campaign. MOCKDOCK comprises the seven configurations that meet strict correlation, pose-recovery, and replicate-stability criteria. (B) Chemical language models generate novel molecules conditioned on a model-visible set of weak binders and a required core fragment constraint. Generated outputs are evaluated for strict fragment inclusion, medicinal chemistry filters, pose validity against a crystallographic reference, and docking score.

Using MOCKDOCK, we benchmarked nine CLMs across four model families: autoregressive reinforcement learning,^33^ reaction-based scaffold decoration,^11,34^ masked discrete diffusion,^35^ and continuous-time discrete flows.^36^ Each model was evaluated under a budget of 1,000 oracle calls per run across five independent replicates. Generative performance depended strongly on the starting fragment, with LibINVENT^11^ outperforming other models on most tasks. Even when constrained to a core fragment and its binding pose, favorable docking scores frequently coincided with lower drug-likeness and reduced synthetic accessibility compared to human-designed reference compounds. By jointly assessing generative yield, binding-pose preservation, chemical quality, and docking scores, MOCKDOCK provides a more comprehensive evaluation of CLMs for fragment-constrained molecular generation and their ability to produce viable candidates for drug design.

## 2 Comparison to Related Works

Existing benchmarks for CLMs are largely separated into ligand-based platforms that evaluate property optimization, and structure-based platforms that incorporate receptor docking. Table 1 shows a comparison between MOCKDOCK and these benchmarks.

**Table 1:** Comparison of chemical language model benchmarks.

| **Benchmark** | **Evaluation Type** | **Ligand Preparation** | **Fragment Constraint** | **Med Chem Filters** | **Pose Validation** | **Budget Constraint** | **Score Normalization** |
|---|---|---|---|---|---|---|---|
| GuacaMol<sup>13</sup> | Similarity | N/A | N | N | N/A | N | N/A |
| MOSES<sup>14</sup> | Distribution | N/A | N | N | N/A | N | N/A |
| MolOpt<sup>15</sup> | Multi-objective | N/A | N | N | N/A | Y | N/A |
| DOCKSTRING<sup>22</sup> | Docking | N | N | N | N | N | N |
| smina-docking-benchmark<sup>23</sup> | Docking | N | N | N | N | N | N |
| MolScore<sup>25</sup> | Multi-objective | Y | N | Y | N | Y | Configurable |
| MOCKDOCK | Docking | Y | Y | Y | Y | Y | Y |

### 2.1 Ligand-Based Benchmarks

Early benchmarking suites such as GuacaMol^13^ and MOSES^14^ standardized the evaluation of unconstrained *de novo* generation using 2D metrics, including chemical validity, uniqueness, novelty, physicochemical property distributions, and fingerprint similarity to known actives. Subsequent efforts expanded task diversity and enforced sample efficiency constraints: Therapeutics Data Commons (TDC)^37^ provided unified access to QSAR activity predictors trained on ExCAPE-DB^38^ (such as GSK3*β*, JNK3, and DRD2), and the MolOpt benchmark^15^ consolidated 23 property and QSAR tasks under a strict 10,000-call oracle budget, becoming a standard benchmark for modern CLMs.^33,35,39,40^

However, ligand-based benchmarks have three key limitations for practical drug design.^41^ First, because tasks are formulated as unconstrained optimization, they do not evaluate whether a model can elaborate a specific chemical starting point while respecting the steric and electronic geometry of a protein binding site. Second, QSAR models trained on retrospective data have limited applicability domains and often fail when generative models explore unfamiliar chemical space, allowing optimization algorithms to exploit unreliable predictions.^16–19^ Third, many benchmarks omit medicinal chemistry filters such as structural alert screens or synthetic accessibility checks during evaluation, even though including them can substantially change model rankings.^42^

### 2.2 Structure-Based Benchmarks using Docking

To overcome the limitations of 2D surrogate predictors, structure-based benchmarks incorporate explicit 3D protein–ligand docking into the evaluation loop. Both DOCKSTRING^22,43^ and the `smina-docking-benchmark`^23,44^ are such examples. Comparative studies have shown that structure-based docking objectives guide CLMs toward more diverse chemotypes and realistic receptor interaction profiles than ligand-based QSAR models.^24^ More recently, modular frameworks such as MolScore^25^ have integrated automated ligand preparation, medicinal chemistry filters, and multiple docking backends under configurable oracle budgets.

Despite incorporating receptor context, existing docking benchmarks for CLMs evaluate *de novo* molecules without known experimental binding poses, relying primarily on docking scores. However, favorable docking scores do not necessarily reflect plausible binding modes.^24,26,45^ Without an experimental reference structure, there is no direct way to assess the accuracy of the predicted binding pose.^27^

### 2.3 Design Criteria of MOCKDOCK

MOCKDOCK addresses the gaps identified above (Table 1). Whereas both ligand-based and structure-based benchmarks evaluate unconstrained generation, MOCKDOCK requires models to retain and elaborate a specified substructure. Each benchmark task uses a co-crystal structure to provide an experimental reference for evaluating the predicted binding poses of generated analogs, a feature absent from existing *de novo* docking benchmarks. Two additional design choices are specific to our setting. First, internal pre-filtering steps are disabled in all CLMs so that invalid and duplicate molecules are charged against the oracle budget, ensuring results reflect true generative efficiency. Second, generated analogs are compared with the human-designed series on drug-likeness (QED^46^), synthetic complexity (SA score^47^), medicinal chemist preference (MolSkill^48^), structural liabilities (STOPLIGHT^49^), and retrosynthetic feasibility (AiZynthFinder^50^), which addresses the omission of medicinal chemistry filters noted in Section 2.1.

## 3 Methods

This section describes the pipeline that transforms ChEMBL^28,29^ and Protein Data Bank (PDB)^30,31^ data into a curated set of docking benchmarks, followed by replicate testing to select the final tasks. Table S1 summarizes dataset statistics at each processing stage.

### 3.1 Target Identification and Data Retrieval

Benchmark construction began by systematically querying the ChEMBL36 database for all Homo sapiens single-protein targets, which were cross-referenced with the PDB via UniProt accessions^51^ to retrieve corresponding holo structures determined at ≤3.0 Å resolution by X-ray crystallography or electron microscopy.

### 3.2 Drug-Likeness Filtering

Co-crystallized ligands were subjected to lenient drug-likeness filtering to eliminate experimental artifacts and non-drug-like matter. Criteria included a molecular weight of 200 to 800 Da, at least one ring system, presence of nitrogen or oxygen heteroatoms (“[N,O]” SMARTS filter), cLogP between −2 and 7,^52^ and a maximum of 15 rotatable bonds.

### 3.3 Bioactivity Integration and Assay Matching

For each retained reference ligand, ChEMBL was queried for associated direct binding assays (type B) containing valid pChEMBL values. To ensure meaningful structure-activity relationship (SAR) data, we retained only assays containing at least 20 quantified compounds spanning ≥1.0 log unit of activity. Qualifying assays were matched to PDB structures through Morgan fingerprint^53^ similarity (radius 2, 2048 bits) using a Tanimoto similarity threshold of 0.99, confirming exact matches of the reference ligand within the compound series. Duplicate pChEMBL values for the same compound were consolidated using the median.

### 3.4 Fragment Constraint Generation via MCS

Maximum common substructures (MCS) were computed relative to the reference ligand for each assay using the RDKit^54^ FMCS module. Input SMILES were standardized (salt stripping, charge neutralization, canonical SMILES) before MCS computation. To guarantee that the MCS represented a true common scaffold, the substructure was required to be conserved across all evaluated compounds (up to 100 compounds per assay). Strict matching criteria enforced exact elemental identities, bond orders, and valences, while requiring ring bonds to match only existing rings and preserving intact ring systems. The resulting SMARTS was matched against the reference ligand to extract a clean, kekulized SMILES fragment. Finally, to ensure the constraint was structurally meaningful, the resulting MCS SMILES was required to be syntactically valid, devoid of generic query bonds (∼), and have a molecular weight greater than 90 Da.

### 3.5 Receptor and Ligand Preparation

Target receptors were extracted from macromolecular Crystallographic Information Files (mmCIF) via ProDy,^55^ retaining all protein chains containing atoms within 5.0 Å of the bound reference ligand. Organic ligands and solvent molecules were removed, and the receptor underwent refinement via Reduce2^56,57^ to add missing hydrogens and optimize the hydrogen-bond network. Grid maps for AutoDock-GPU^32^ were generated using Meeko,^58^ centered on the reference ligand with a 5.0 Å padding.

Corresponding ligand series from ChEMBL were standardized as described in Section 3.4. MolScrub^59^ was deployed to enumerate physiologically relevant tautomers and ionization states (pH 6.4–8.4, up to 16 states per compound). 3D conformers (one per state to minimize docking runtime) were generated using the Experimental-Torsion Knowledge Distance Geometry version 3 (ETKDGv3)^60^ algorithm with small-ring torsion angle sampling enabled and random coordinate fallback for strained systems. After embedding, each conformer was energy-minimized for up to 200 iterations with a 100.0 Å non-bonded cutoff using Merck Molecular Force Field 94s (MMFF94s),^61^ with Universal Force Field (UFF)^62^ serving as a fallback when MMFF94s parameters were unavailable. Final ligand preparation and conversion to PDBQT format were performed using Meeko.^58^

### 3.6 Docking Protocol and Structural Validation

All docking was performed with AutoDock-GPU,^32^ generating 10 poses per ligand. Prior to docking, a 2D substructure filter was used to confirm MCS inclusion. Pose accuracy was validated by calculating the RMSD of the MCS atoms between the docked pose and the reference crystal ligand. A strict 2.0 Å threshold was used to designate a valid binding pose. Docking selection followed an RMSD-first protocol: the best-scoring pose passing the RMSD threshold was recorded; if no poses passed, the top-scoring pose was recorded but flagged as invalid.

Mapping assay series to compatible structures resulted in 6,976 unique docking configurations, of which 6,840 (98.1%) ran successfully. The total wall-clock time for the full campaign was 204 hours using 40 CPU cores and 1 NVIDIA V100 GPU (∼2.60 s/compound).

### 3.7 Benchmark Selection via Replicate Testing

Because AutoDock-GPU is stochastic, we tested the top candidate systems across five independent docking runs to ensure reproducible results. From the 6,840 completed configurations, we took the top 30 systems ranked by Spearman correlation with experimental pChEMBL bioactivity (among those with at least a 75% pose pass rate at ≤2.0 Å RMSD). From these, we selected seven benchmarks that showed strong correlation with bioactivity, low variation across replicates, and reliable pose recovery.

Six benchmarks were derived directly from ChEMBL (CHK1, DPP4, ITK, PEPCK, TTK, and VEGFR2); a seventh (PptT) was manually curated from a published *M. tuberculosis* PptT inhibitor series^63^ not indexed in ChEMBL36. Table 2 summarizes the seven selected benchmarks with mean ± standard deviation across the five replicate runs. Chemical structures of the MCS fragment constraints are shown in Figure 2. See Supplementary Section S2 for replicate statistics across all candidate systems.

**Figure 2:**
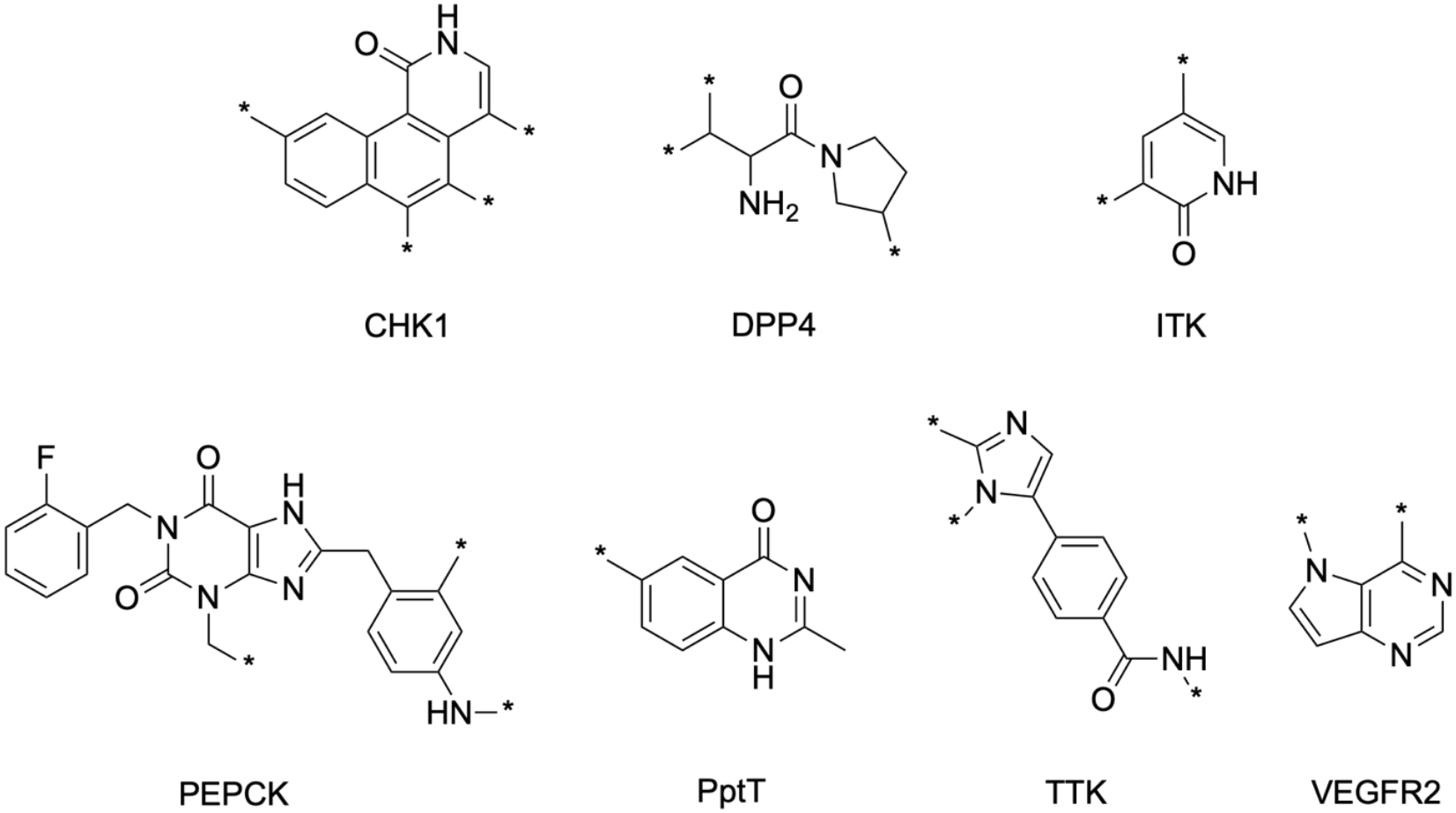
Chemical structures of the fragment constraints for each MOCKDOCK task.

**Table 2:** Summary of seven selected MOCKDOCK tasks. Values for Spearman *ρ* and % Passed RMSD represent mean ± standard deviation across five independent AutoDock-GPU replicate runs with randomized seeds.

| **Target** | **PDB ID** | **# Cmpds** | **Spearman** *ρ* | **% Passed RMSD** | **Score Range** |
|---|---|---|---|---|---|
| CHK1 | 2R0U | 44 | −0.83 ± 0.01 | 76.8 ± 2.7 | [−11.79, −6.44] |
| DPP4 | 2HHA | 36 | −0.86 ± 0.02 | 100.0 ± 0.0 | [−11.29, −8.78] |
| ITK | 3QGW | 22 | −0.83 ± 0.03 | 99.1 ± 1.8 | [−10.09, −7.67] |
| PEPCK | 2GMV | 21 | −0.80 ± 0.02 | 100.0 ± 0.0 | [−11.79, −9.26] |
| PptT | 8GKF | 60 | −0.74 ± 0.02 | 93.0 ± 1.6 | [−18.15, −9.25] |
| TTK | 3WZJ | 25 | −0.78 ± 0.01 | 91.2 ± 4.7 | [−11.81, −7.87] |
| VEGFR2 | 3VHE | 24 | −0.87 ± 0.00 | 100.0 ± 0.0 | [−12.41, −9.56] |

### 3.8 Scoring

To simulate prospective hit optimization, each benchmark’s bioactivity data is split by a percentile-based threshold: compounds in the bottom 25th percentile of the pChEMBL activity range constitute the model-visible set, used to initialize generative models, while the remaining compounds form a hidden validation set of potent analogs. This setup tests whether models can start from weak binders and discover more potent analogs, as opposed to interpolating among known actives.

Each generated molecule is scored in four steps:

1. Chemical validity and fragment adherence. The SMILES must parse as a valid molecule and contain the MCS fragment (2D substructure match via RDKit).
2. Medicinal chemistry filters. Physicochemical filters require molecular weight of 100–700 Da, cLogP ∈ [−3.0, 6.5],^52^ and ≤10 rotatable bonds. Structural alert filters apply pan-assay interference compounds (PAINS)^64^ and Bristol-Myers Squibb (BMS) alert rules^65^ via `rd_filters`.^66^
3. Docking and pose validity. Passing molecules are docked as described in Section 3.6. Any molecule for which no pose achieves a core RMSD ≤ 2.0 Å receives a score of 0.0.
4. Score normalization. The best-scoring valid pose is linearly normalized against empirically determined bounds (the lower and upper score bounds established from replicate runs on the reference series), clamped to a minimum of 0.0.

Because generated molecules can surpass the best docking scores observed in the reference series, we evaluated both capped normalization (scores clipped to 1.0) and uncapped normalization schemes. Benchmark results are reported under capped normalization unless stated otherwise.

## 4 Results

### 4.1 Models

We evaluate nine chemical language models across four algorithmic families: the autoregressive reinforcement learning framework ACEGEN^33^ (with six policy optimization variants: A2C,^67^ AHC,^68^ PPO,^69^ PPOD,^70^ REINFORCE,^71^ and REINVENT^72,73^), the scaffold-decorating recurrent network LibINVENT,^11^ the masked discrete diffusion model GenMol,^35^ and the continuous-time discrete flow model InVirtuoGen.^36^ Each model was evaluated across five independent replicate runs per task with a budget of 1,000 oracle calls per run, following the fixed-budget evaluation precedent of MolOpt^15^ adapted to docking. Model architectures and implementation details are described in Supplementary Section S4.

To evaluate true sample efficiency, we disabled all internal model filters. Most generative model packages include internal pipelines that silently discard invalid or duplicate SMILES before returning outputs, which artificially spares oracle budget. In MOCKDOCK, all generated SMILES, including invalid and duplicate structures, were scored against the oracle and counted toward the 1,000-call limit.

### 4.2 Sampling Metrics

We evaluate generative quality independently of oracle performance across six sampling metrics, visualized across four primary metrics in Figure 3 and two in Supplementary Section S6:

**Figure 3:**
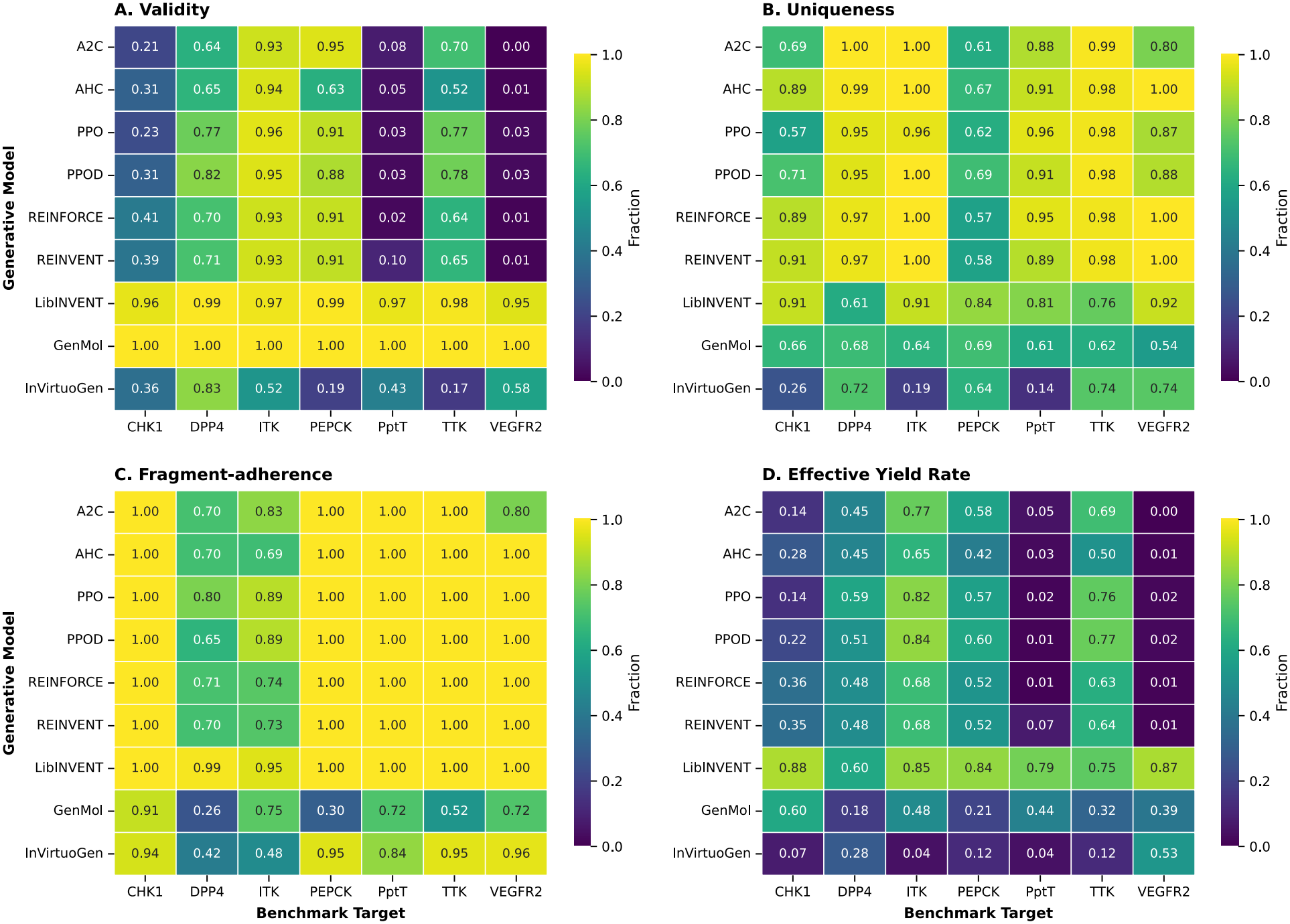
Generative quality metrics across the seven MOCKDOCK benchmark targets for nine chemical language models, showing the mean across five independent replicates: (A) Validity, (B) Uniqueness, (C) Fragment adherence, and (D) Effective Yield Rate. Novelty and medicinal chemistry filter pass rates across all targets are provided in Supplementary Section S6.

- **Validity:** Fraction of all generated SMILES that parse as chemically valid molecules.
- **Uniqueness:** Fraction of valid molecules that are structurally unique by canonical SMILES.
- **Fragment-adherence:** Fraction of unique, valid molecules containing the required MCS fragment by 2D substructure match.
- **Novelty:** Fraction of unique, valid molecules absent from the model-visible set.
- **Effective Yield Rate (EYR):** Fraction of all generated SMILES that are simultaneously valid, unique, novel, and fragment-adherent.
- **Med Chem Pass Rate:** Fraction of EYR molecules passing the physicochemical and structural alert filters described in Section 3.8.

Effective yield rates (EYR) varied widely across targets and models. LibINVENT achieved the highest yield on nearly every target (trailing only PPO and PPOD on TTK) due to consistently high validity. GenMol maintained 100% validity across all tasks, but its yield was held back by lower uniqueness and fragment-adherence. InVirtuoGen had the lowest yield on most targets due to low validity and frequent duplicates, performing substantially better only on VEGFR2. Novelty and medicinal chemistry pass rates remained high across all architectures on qualifying runs (Supplementary Section S6).

Several target-specific drops came down to how each model handles exit-vector bonds. For ACEGEN models, validity and EYR collapsed on PptT and VEGFR2. On these two targets, the MCS fragments contain aromatic rings written in lowercase SMILES (e.g., ‘n’, ‘c’); because PromptSMILES moves the fragment to the start of the sequence, aromatic rings split across the fragment–extension boundary fail RDKit kekulization and are rejected as invalid. To our knowledge, this PromptSMILES failure mode has not been previously reported. For GenMol, fragment adherence fell sharply on DPP4 and PEPCK, the two targets with aliphatic C–C exit vectors that fall outside the BRICS cleavage rules used in its training. Similarly, LibINVENT’s steepest drop in uniqueness occurred on DPP4. Unlike the other cores, DPP4 has two exit vectors branching from the same aliphatic carbon; we hypothesize that this bifurcated attachment pattern is underrepresented in the reaction-sliced training data used for its prior, causing the model to repeat molecules and fail to optimize reliably.

### 4.3 Optimization Metrics

Optimization performance is assessed using Average Top-100, defined as the mean score of the 100 highest-scoring unique molecules at the end of each run (Section 3.8). Following standard optimization benchmarks (MolOpt, TDC), runs producing fewer than 100 unique qualifying molecules are zero-padded to 100 so sparse runs cannot inflate their average. Table 3 reports this metric across five independent replicate runs. Corresponding results for Average Top-10 and AUC Top-10 are provided in Supplementary Section S7.

**Table 3:** Average Top-100 performance across seven MOCKDOCK tasks for tested chemical language models. Entries report the mean ± standard deviation across five independent runs.

| **Target** | **A2C** | **AHC** | **PPO** | **PPOD** | **REINFORCE** | **REINVENT** | **LibINVENT** | **GenMol** | **InVirtuoGen** |
|---|---|---|---|---|---|---|---|---|---|
| CHK1 | 0.41 ± 0.08 | 0.59 ± 0.02 | 0.30 ± 0.12 | 0.52 ± 0.16 | 0.63 ± 0.03 | 0.63 ± 0.02 | **0.99 ± 0.02** | 0.84 ± 0.04 | 0.13 ± 0.07 |
| DPP4 | **0.77 ± 0.05** | 0.74 ± 0.04 | 0.65 ± 0.13 | 0.67 ± 0.07 | 0.70 ± 0.04 | 0.68 ± 0.05 | 0.32 ± 0.39 | 0.43 ± 0.17 | 0.12 ± 0.08 |
| ITK | 0.92 ± 0.05 | 0.85 ± 0.07 | 0.92 ± 0.07 | 0.97 ± 0.02 | 0.87 ± 0.03 | 0.89 ± 0.03 | **0.99 ± 0.02** | 0.83 ± 0.17 | 0.07 ± 0.02 |
| PEPCK | 1.00 ± 0.00 | 0.97 ± 0.02 | 1.00 ± 0.00 | **1.00 ± 0.00** | 0.98 ± 0.00 | 0.98 ± 0.01 | **1.00 ± 0.00** | 0.79 ± 0.06 | 0.40 ± 0.32 |
| PptT | 0.11 ± 0.09 | 0.08 ± 0.05 | 0.06 ± 0.02 | 0.06 ± 0.02 | 0.05 ± 0.00 | 0.14 ± 0.06 | **0.49 ± 0.11** | 0.27 ± 0.03 | 0.04 ± 0.03 |
| TTK | 0.53 ± 0.06 | 0.53 ± 0.03 | 0.64 ± 0.06 | 0.66 ± 0.06 | 0.54 ± 0.03 | 0.54 ± 0.03 | **0.98 ± 0.02** | 0.45 ± 0.07 | 0.13 ± 0.02 |
| VEGFR2 | 0.00 ± 0.00 | 0.00 ± 0.00 | 0.00 ± 0.00 | 0.00 ± 0.00 | 0.00 ± 0.00 | 0.00 ± 0.00 | **0.85 ± 0.08** | 0.39 ± 0.08 | 0.21 ± 0.19 |
| Sum | 3.74 | 3.76 | 3.57 | 3.88 | 3.77 | 3.87 | **5.62** | 4.00 | 1.10 |
| Rank | 7 | 6 | 8 | 3 | 5 | 4 | **1** | 2 | 9 |

Task difficulty varied across the seven benchmarks (Table 3). Most models performed well on ITK and PEPCK, whereas DPP4 favored the ACEGEN models over LibINVENT and GenMol. On CHK1, TTK, and VEGFR2, performance depended heavily on the architecture, with LibINVENT leading all three and GenMol competitive on CHK1 while other models lagged or collapsed. PptT was the only task that remained difficult for every model. Overall, LibINVENT ranked first by leading on six of the seven targets, with its only sharp drop on DPP4 accompanied by high replicate variance. The six ACEGEN variants clustered closely in total score, all scoring poorly on PptT and collapsing on VEGFR2 due to the PromptSMILES kekulization failure. InVirtuoGen ranked last overall because its low effective yield left most of the Top-100 buffer empty under zero-padding. Optimization trajectories and uncapped normalization comparisons are provided in Supplementary Section S7.

### 4.4 Chemical Quality Metrics

To assess whether generated molecules remain chemically viable, we compare the Effective Yield Rate set against the experimental reference series using five chemical quality metrics:

- **Quantitative Estimate of Drug-likeness (QED)**:^46^ An empirical composite score (0–1, higher is better) integrating molecular weight, cLogP, polar surface area, and rotatable bonds into an underlying desirability function.
- **Synthetic Accessibility (SA) Score**:^47^ A fragment-based heuristic score (1–10, lower is better) quantifying structural rarity and synthetic complexity relative to known chemical space.
- **MolSkill**:^48^ A preference model trained on pairwise rankings by medicinal chemists, returning a score (lower is better) reflecting predicted chemical attractiveness and druggability.
- **STOPLIGHT**:^49^ A composite medicinal chemistry scoring system (0–2; lower is better) aggregating categorical alerts into a continuous penalty score where lower values indicate fewer predicted liabilities.
- **AiZynthFinder State Score**:^50^ The top retrosynthetic route score (0–1, higher is better) from AiZynthFinder, reflecting computational synthetic feasibility within a curated reaction template library.

As shown in Figure 4, the distributions of generated molecules diverge substantially from the reference series across all benchmarks, indicating that docking optimization does not inherently preserve drug-like chemical space. To quantify these shifts, we calculate Cliff’s Delta (*δ* ∈ [−1, 1])^74^ relative to the reference series. Table 4 reports macro-averaged effect sizes across the five high-yield targets (CHK1, DPP4, ITK, PEPCK, and TTK).

**Figure 4:**
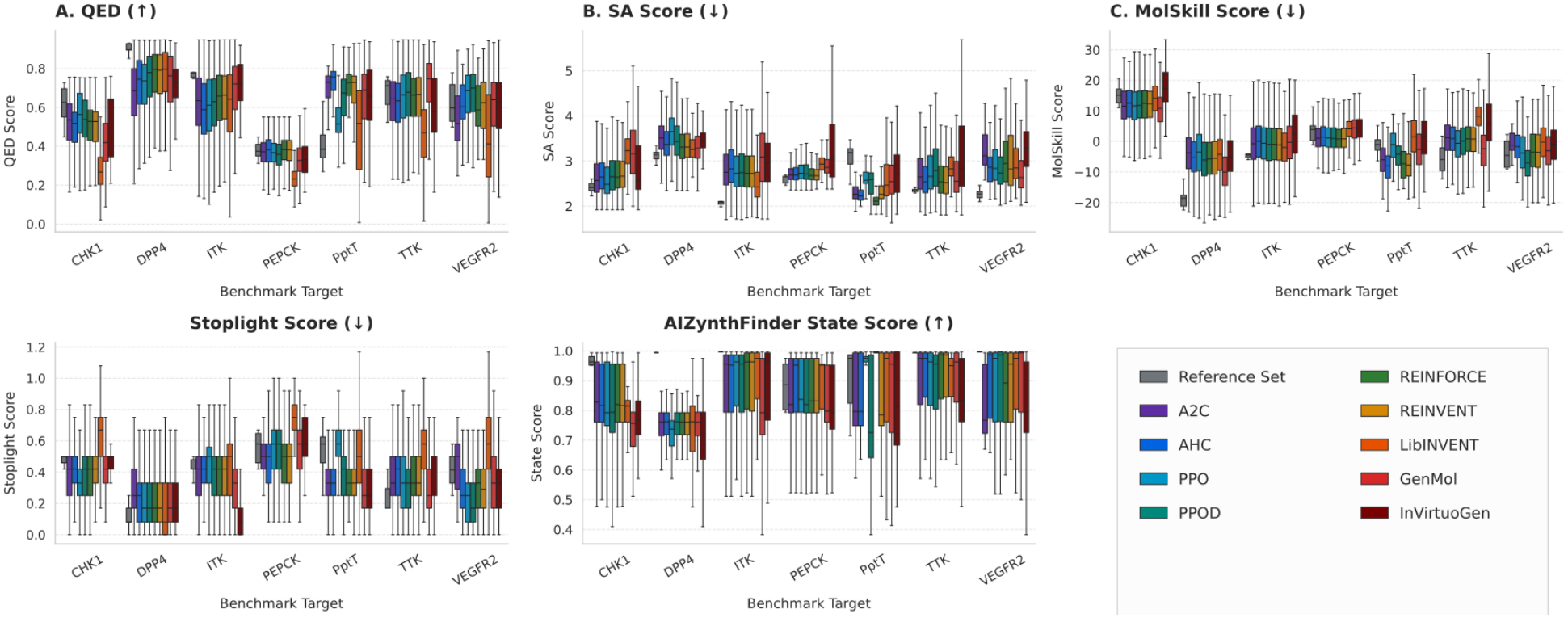
Distribution of chemical quality metrics across all seven benchmark tasks for the reference series and generated molecules in the Effective Yield Rate set: (A) QED ↑, (B) Synthetic Accessibility Score ↓, (C) MolSkill Score ↓, (D) STOPLIGHT Score ↓, and (E) AiZynthFinder State Score ↑, with arrows indicating favorable direction. Boxplots show the median center line, interquartile range box bounds, and 1.5× IQR whiskers across experimental replicates. Sparser distributions for PptT and VEGFR2 reflect lower yield on those targets.

**Table 4:** Mean Cliff’s Delta (*δ* ∈ [− 1, 1]) of generated molecules relative to experimental reference series across high-yield targets (CHK1, DPP4, ITK, PEPCK, TTK). Arrows indicate favorable direction (↑higher, ↓ lower). Best values per column are bolded. Full target breakdowns are in Supplementary Section S8.

| **Model** | **QED** (↑) | **SA Score** (↓) | **MolSkill** (↓) | **STOPLIGHT** (↓) | **AiZynthFinder** (↑) |
|---|---|---|---|---|---|
| **A2C** | +0.01 | +0.19 | +0.32 | -0.16 | -0.26 |
| **AHC** | +0.00 | +0.15 | +0.36 | -0.14 | -0.25 |
| **PPO** | +0.04 | +0.21 | +0.29 | -0.20 | -0.29 |
| **PPOD** | +0.07 | +0.22 | +0.29 | -0.22 | -0.31 |
| **REINFORCE** | **+0.11** | **+0.11** | +0.31 | **-0.25** | **-0.22** |
| **REINVENT** | +0.10 | **+0.11** | +0.31 | -0.24 | **-0.22** |
| **LibINVENT** | -0.38 | +0.43 | +0.50 | +0.29 | -0.34 |
| **GenMol** | +0.04 | +0.34 | **+0.26** | **-0.25** | -0.44 |
| **InVirtuoGen** | +0.05 | +0.33 | +0.53 | -0.19 | -0.44 |

Across architectures, optimizing docking scores results in generated molecules that diverge substantially from the chemical quality of the reference sets. Models that achieve top docking scores often do so at the expense of drug-likeness and synthetic accessibility. This tradeoff is most pronounced in LibINVENT: despite achieving the highest optimization scores on six of the seven targets, LibINVENT shows lower drug-likeness, higher synthetic complexity, and more structural alerts across all ChEMBL benchmarks than the human-designed reference series. In contrast, ACEGEN reinforcement learning models maintain baseline drug-likeness without increasing structural alerts. However, predicted synthesizability decreases across all models on the high-yield ChEMBL targets. Additional heatmaps of effect sizes and yield distributions are provided in Supplementary Section S8.

Table 5 details qualifying models on the lower-yield targets PptT and VEGFR2. On PptT, all three models improve across every metric—including predicted synthesizability—relative to the reference series. On VEGFR2, all three models incur substantial increases in synthetic complexity, with LibINVENT also degrading drug-likeness and introducing additional structural alerts. Individual task breakdowns and distribution shifts across all seven benchmarks are detailed in Supplementary Section S8.

**Table 5:** Cliff’s Delta (*δ* ∈ [−1, 1]) relative to the reference series on PptT and VEGFR2 for models producing at least 20 qualifying molecules in every replicate run. Arrows indicate favorable direction (↑higher, ↓lower). Best values per target and metric are bolded. Single-replicate distributions and lower yield thresholds are detailed in Supplementary Section S8.

| **Target** | **Model** | **QED** (↑) | **SA Score** (↓) | **MolSkill** (↓) | **STOPLIGHT** (↓) | **AiZynthFinder** (↑) |
|---|---|---|---|---|---|---|
| PptT | LibINVENT | +0.33 | -0.64 | -0.09 | -0.16 | **+0.37** |
|  | GenMol | **+0.88** | **-0.66** | **-0.44** | -0.70 | +0.28 |
|  | InVirtuoGen | +0.87 | -0.46 | -0.16 | **-0.73** | +0.15 |
| VEGFR2 | LibINVENT | -0.25 | +0.93 | +0.40 | +0.17 | -0.78 |
|  | GenMol | +0.36 | **+0.69** | **+0.11** | -0.59 | **-0.43** |
|  | InVirtuoGen | **+0.38** | +0.96 | +0.34 | **-0.72** | -0.92 |

### 4.5 Molecular Weight Bias in Docking Optimization

Empirical scoring functions can be biased toward molecules with higher molecular weights (MW), as larger molecules tend to form more nonspecific contacts, resulting in more favorable predicted binding energies.^24,42,45,75^ In MOCKDOCK’s reference series, experimental bioactivity correlates with molecular weight across six of the seven targets, and AutoDock-GPU^32^ docking scores correlate similarly (Table 6). While docking scores outperform molecular weight on CHK1, DPP4, PEPCK, and VEGFR2, molecular weight alone correlates better with experimental potency than docking scores on ITK and TTK, showing that size progression in these series mirrors experimental SAR as well as or better than the scoring function.

**Table 6:** Spearman rank correlation (*ρ*) of AutoDock-GPU docking scores (*ρ*_Dock_) and molecular weight (*ρ*_MW_) with experimental bioactivity (pActivity) across the seven MOCKDOCK benchmarks. All correlations are oriented so that positive values indicate agreement with experimental potency. Values of *ρ*_Dock_ are computed by correlating replicate-averaged AutoDock-GPU docking scores with experimental bioactivity across the reference series, whereas Table 2 reports the mean and standard deviation of per-replicate correlations. The predictive advantage (Δ*ρ* = *ρ*_Dock_ − *ρ*_MW_) denotes the ranking gain over the naive molecular weight baseline. Full metrics are provided in Supplementary Section S9.

| **Target** | **PDB ID** | **# Cmpds** | **MW Bias** *ρ*(MW, Dock) | *ρ*<sub>Dock</sub> | *ρ*<sub>MW</sub> | Δ*ρ* |
|---|---|---|---|---|---|---|
| CHK1 | 2R0U | 44 | 0.824 | 0.829 | 0.613 | **+0.216** |
| DPP4 | 2HHA | 36 | 0.758 | 0.891 | 0.827 | **+0.064** |
| ITK | 3QGW | 22 | 0.922 | 0.844 | 0.891 | -0.047 |
| PEPCK | 2GMV | 21 | 0.810 | 0.813 | 0.726 | **+0.086** |
| PptT | 8GKF | 60 | 0.204 | 0.742 | 0.035 | **+0.706** |
| TTK | 3WZJ | 25 | 0.815 | 0.771 | 0.852 | -0.082 |
| VEGFR2 | 3VHE | 24 | 0.857 | 0.870 | 0.750 | **+0.120** |

Conversely, PptT is the sole benchmark where potency is decoupled from molecular size. In the PptT series, molecular weight shows essentially no correlation with experimental potency or docking score. Nevertheless, AutoDock-GPU scores remain strongly predictive of bioactivity, yielding a predictive advantage over molecular weight alone. Additional correlation metrics and lipophilicity analyses across all benchmarks are detailed in Supplementary Section S9.

The molecular weight distributions of generated compounds differ substantially across models (Figure 5). On CHK1, where docking scores correlate strongly with molecular weight, LibINVENT drifts toward much heavier compounds, frequently exceeding 500 Da, while ACEGEN models stay smaller. In contrast, on PptT, where higher molecular weights do not improve docking scores, LibINVENT generates lighter molecules with a weaker correlation between molecular weight and docking score. Its performance advantage over other models is also considerably reduced. Complete scatter plots and lipophilicity comparisons across all seven targets are provided in Supplementary Section S9.

**Figure 5:**
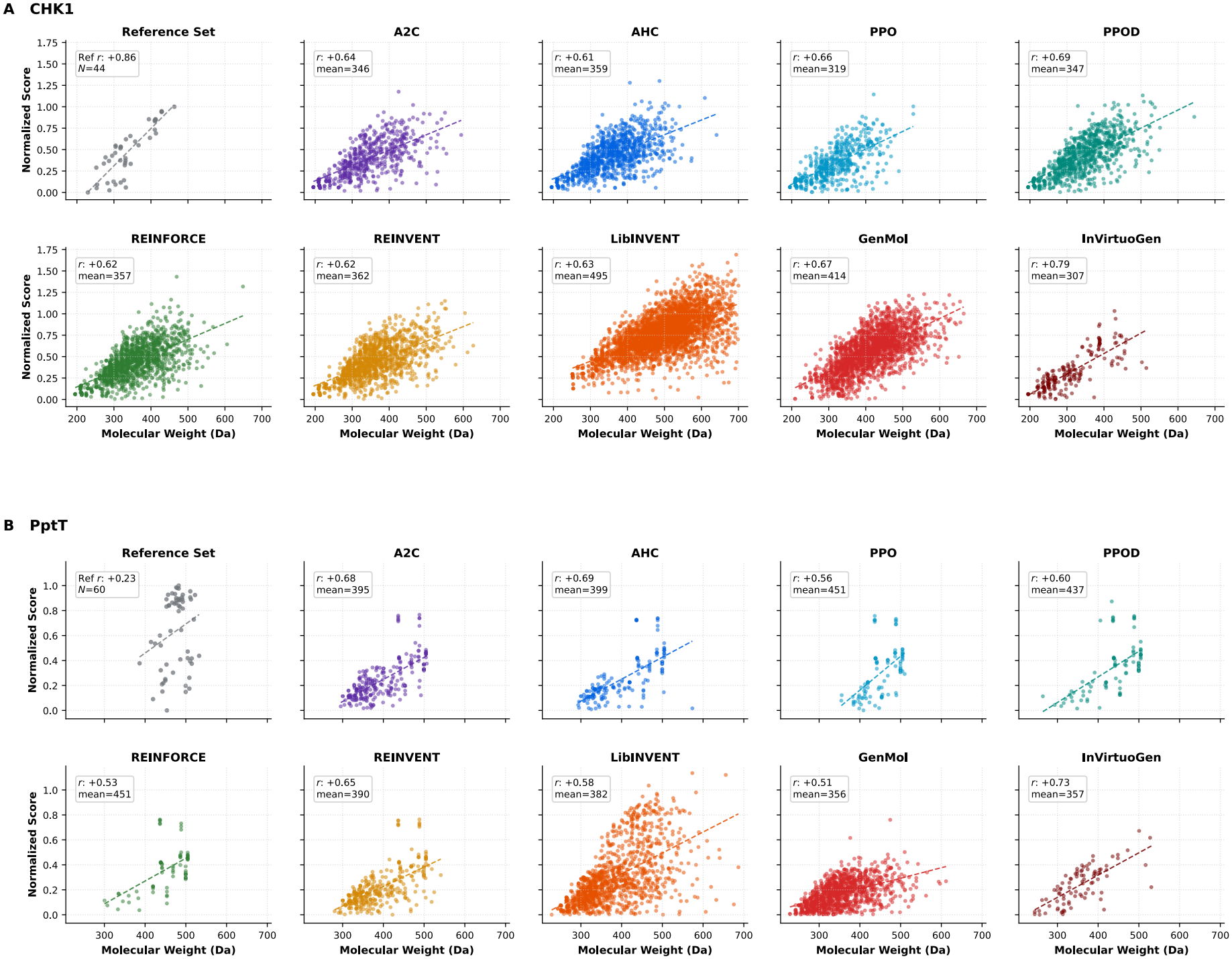
Molecular weight vs. normalized docking score across models for representative targets with contrasting molecular weight bias, plotting unclipped normalized scores from capped runs. (A) CHK1, where docking score correlates strongly with molecular weight and models explore analogs *>* 500 Da. (B) PptT, where docking score is largely decoupled from molecular weight. Target-level scatter plots and lipophilicity distributions are detailed in Supplementary Section S9.

### 4.6 Ablation of the Crystallographic Pose Constraint

To test whether the crystallographic pose constraint prevents scoring-function exploitation, we repeated all benchmark runs with the core RMSD filter disabled `(require_pose_rmsd = False)`. Under this setting, molecules are scored using their top-ranked docking pose as long as they contain the 2D fragment, regardless of whether the docked core aligns with the experimental crystal pose. We then evaluated pose recovery and chemical quality across the resulting candidate pools.

Removing the pose filter causes a widespread loss of pose recovery across every target and architecture (Figure 6A and Table 7). Under standard MOCKDOCK, models receive docking rewards only when the core aligns within 2.0 Å of the crystal reference, and most generated molecules satisfy this threshold. When the constraint is disabled, pose pass rates drop by roughly half across all architectures, and the median core RMSD of scored poses rises above 4.0 Å for every model except GenMol. Although removing the filter inflates raw Top-100 docking scores, evaluating those candidate pools post hoc against the 2.0 Å cutoff collapses their scores well below the constrained baseline (Supplementary Section S10).

**Figure 6:**
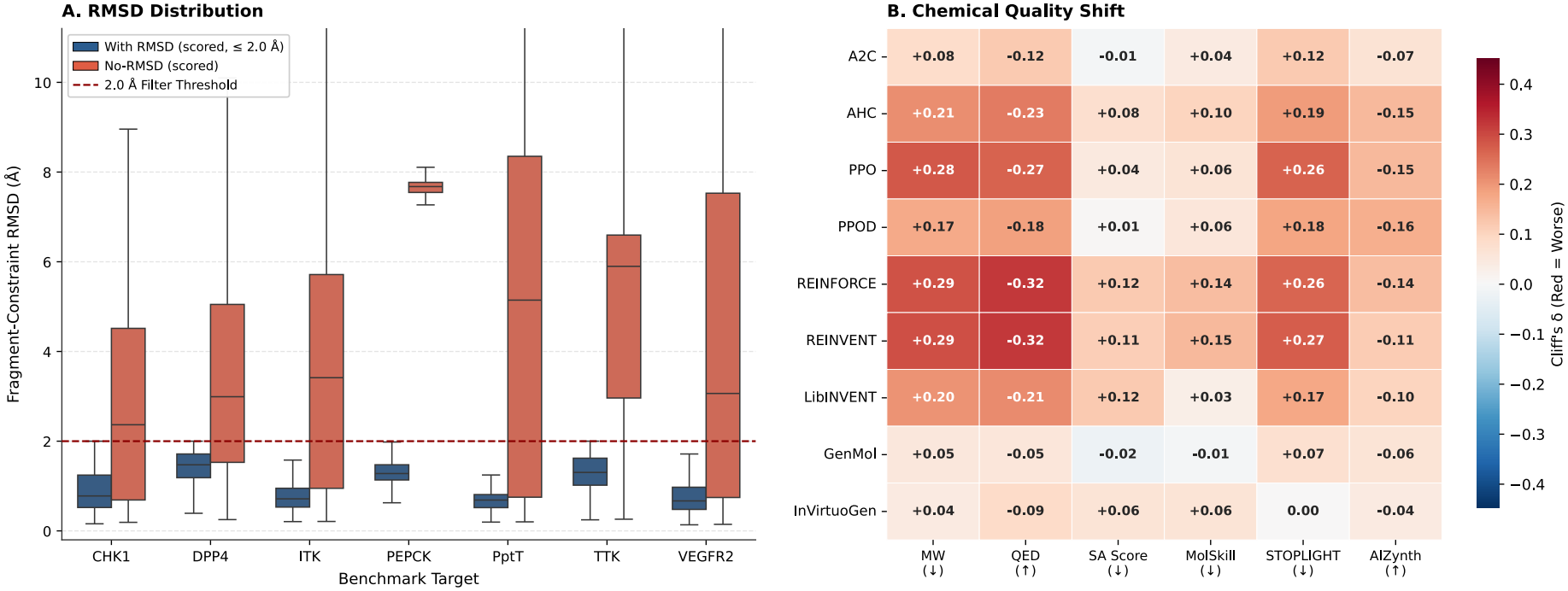
Impact of crystallographic pose constraint ablation. (A) Core heavy-atom RMSD of scored poses under With-RMSD (≤2.0 Å, blue) and No-RMSD (unconstrained, red) across all seven targets; the dashed line marks the 2.0 Å threshold. (B) Macro-averaged Cliff’s Delta (*δ*) across the full EYR population on high-yield targets comparing No-RMSD against With-RMSD runs. Red shading indicates quality degradation and blue indicates improvement.

**Table 7:** Ablation of the crystallographic pose constraint across the five high-yield MOCKDOCK targets (CHK1, DPP4, ITK, PEPCK, and TTK). Median core RMSD compares scored poses under With-RMSD (≤ 2.0 Å) against unconstrained No-RMSD poses. Disabling the filter inflates raw Top-100 scores while sharply reducing pose pass rates, increasing core RMSD, and worsening molecular weight and drug-likeness across nearly all models.

| **Model** | **Top-100 Score**<br>**With → No-RMSD** | **% Passed RMSD**<br>**With → No-RMSD** | **Median RMSD**<br>**With → No-RMSD (Å)** | Δ**MW**<br>**(Da)** | Δ**QED**<br>(↑) |
|---|---|---|---|---|---|
| **A2C** | 0.73 → 0.84 | 67.1% → 28.3% | 1.20 → 4.67 | +9.9 | −0.031 |
| **AHC** | 0.74 → 0.86 | 67.3% → 27.2% | 1.20 → 4.71 | +26.8 | −0.066 |
| **PPO** | 0.70 → 0.91 | 70.0% → 29.7% | 1.20 → 4.57 | +37.2 | −0.063 |
| **PPOD** | 0.76 → 0.93 | 70.2% → 29.1% | 1.18 → 4.60 | +24.1 | −0.050 |
| **REINFORCE** | 0.74 → 0.85 | 68.3% → 28.3% | 1.18 → 4.66 | +38.7 | −0.090 |
| **REINVENT** | 0.75 → 0.85 | 68.7% → 26.9% | 1.18 → 4.78 | +39.2 | −0.093 |
| **LibINVENT** | 0.86 → 1.00 | 70.6% → 31.9% | 1.00 → 4.09 | +37.8 | −0.081 |
| **GenMol** | 0.67 → 0.78 | 88.1% → 46.3% | 1.08 → 3.22 | +5.7 | −0.015 |
| **InVirtuoGen** | 0.17 → 0.27 | 67.6% → 36.3% | 1.10 → 4.32 | −3.4 | −0.013 |

Dropping the pose filter also degrades chemical quality across the full EYR population (Figure 6B). Compared with pose-validated runs, disabling the RMSD filter shifts nearly every metric in the unfavorable direction, yielding heavier molecules with lower drug-likeness, higher synthetic complexity, and more structural alerts. These shifts are most pronounced for the ACEGEN RL variants and LibINVENT, whereas GenMol and InVirtuoGen change much less. Tracking molecular weight and QED over the 1,000-oracle budget shows how this divergence develops during optimization (Figure 7). Under active pose guidance, both properties stay relatively stable across the run; without the constraint, RL models and LibINVENT steadily drive molecular weight upward and drug-likeness downward. Enforcing alignment of the core fragment with its crystallographic pose thus ensures that improvements in docking scores reflect the addition of substituents that fit the binding pocket rather than the generation of larger analogs that shift the core out of its crystal pose. Target-level pass rates and trajectories across all seven benchmarks are provided in Supplementary Section S10.

**Figure 7:**
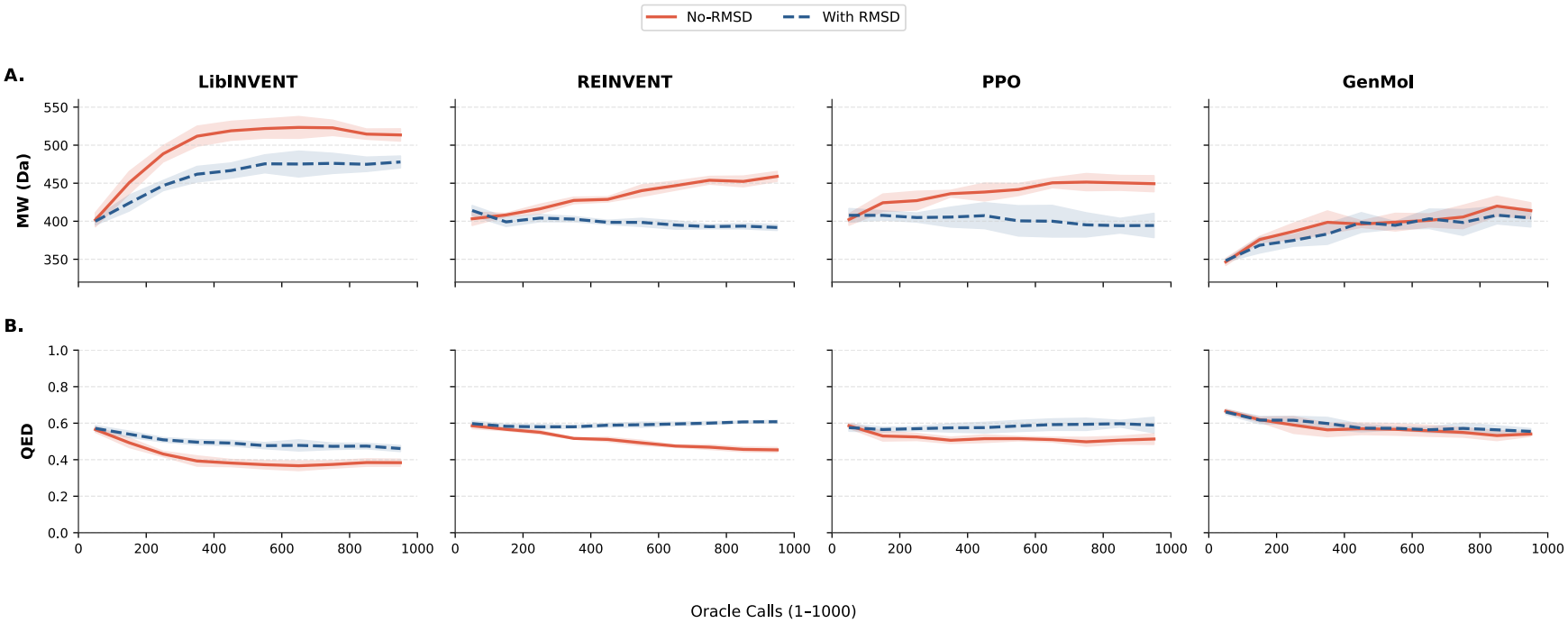
Molecular weight and drug-likeness trajectories over the 1,000-oracle budget across high-yield targets for four representative architectures. Curves show macro-averaged means in 100-call bins with shaded 95% confidence intervals across five replicates for unconstrained (solid red) and constrained (dashed blue) runs: (A) mean molecular weight in Da and (B) mean QED. Target-level trajectories across all seven benchmarks are provided in Supplementary Section S10.

## 5 Discussion

Evaluating models on fragment-constrained docking exposes key differences across architectures that are not captured by unconstrained benchmarks. Across our seven tasks, the results highlight practical trade-offs between sampling yield, docking performance, and chemical quality.

### Fragment Constraints Expose Encoding and Architecture Limitations

Our results show that fragment-constrained generation remains challenging for current CLMs, even for architectures designed or prompted for scaffold elaboration. Across models, failures largely stemmed from rigid assumptions in how molecules are represented or filtered. Methods that reorder SMILES strings around a core (PromptSMILES in ACEGEN^12^), tokenize molecules using fixed cleavage rules (BRICS^76^ in GenMol), or learn from reaction-sliced priors (LibINVENT) struggle when starting cores split across aromatic rings, non-standard bonds, or branched attachment points. Likewise, disabling internal filters on all models revealed high rates of invalid and duplicate generations that are normally hidden. Making CLMs reliable for analog optimization will require representations and constraint mechanisms that handle arbitrary starting fragments without sacrificing chemical validity, quality, or sampling efficiency.

### Multi-Objective Scoring and Independent Quality Evaluation

A natural question is why chemical quality metrics are not included directly in the optimization objective. The challenge is that generative architectures handle multi-objective optimization in fundamentally different ways— from custom nonlinear score transformations in REINVENT and LibINVENT^34^ to simple weighted sums in standard RL or classifier-style guidance in diffusion and flow models. Enforcing a single multi-objective formula would therefore favor some architectures over others and confound the benchmark. Instead, MOCKDOCK gives every model the same simple objective and evaluates chemical quality separately. This separation exposes when high docking scores come at the cost of poor drug-likeness or low synthetic accessibility.

### On the Problem of Molecular Weight Bias

A recognized limitation of docking scoring functions is their tendency to correlate with molecular weight, as larger molecules naturally accumulate more contacts within the binding pocket. Ligand efficiency (LE) metrics are often used to normalize affinity against size, but significant mathematical and thermodynamic flaws in LE as a ranking metric^75^ leave size bias unresolved across structure-based design. We therefore made a practical compromise: AutoDock-GPU^32^ is open-source and GPU-accelerated, evaluating each compound in roughly two to three seconds, which makes repeated 1,000-call evaluations computationally feasible. Rather than attempting to correct empirical scoring terms, MOCKDOCK limits molecular weight inflation through its crystallographic pose constraint. As established in Section 3.8, requiring the conserved core to match the crystal pose within 2.0 Å RMSD forces added substituents to fit within the available pocket space. Our ablation study (Section 4.6) confirms that disabling the pose constraint induces rapid molecular weight increase while more than half of generated molecules lose alignment with the crystallographic binding pose of the core fragment.

### Data Limitations

A major limitation of this benchmark is overlap between our test sets and the models’ pretraining data. LibINVENT was trained explicitly on ChEMBL, from which six of our seven targets are derived, whereas ACEGEN was trained on ChEMBL and ZINC,^77^ and models like GenMol and InVirtuoGen were trained on broader chemical libraries like ZINC^77^ and UniChem.^78^ This overlap most likely contributes to LibINVENT’s scoring advantage, though this advantage is inherently difficult to quantify. Notably, on PptT, a dataset absent from ChEMBL, LibINVENT’s performance advantage narrowed considerably.

### Outlook and Scalability

The MOCKDOCK framework is independent of the underlying docking engine and can accommodate alternative scoring functions, interaction fingerprints, or learned potentials. Future tasks could move beyond strict substructure requirements by evaluating whether generated molecules maintain key protein–ligand interactions, such as conserved hinge-binding hydrogen bonds, without requiring an identical chemical scaffold. Its core design—a fixed experimental scaffold, a pose-validation filter, and independent quality evaluation—can be adapted to future physics-based scoring functions or machine-learning potentials. While the RMSD thresholds and score–property relationships reported here were established with AutoDock-GPU, the benchmarking pipeline itself readily generalizes to alternative oracles.

## 6 Conclusion

While medicinal chemistry campaigns typically begin from an established chemical series, benchmarks for chemical language models have focused almost exclusively on unconstrained *de novo* generation without experimental pose validation. MOCKDOCK addresses these gaps by requiring models to elaborate a specified core fragment while preserving its crystallographic binding pose in each of seven curated tasks. Across nine chemical language models, our results demonstrate that strong performance on unconstrained benchmarks does not ensure success in constrained, structure-based settings. Models frequently optimize docking scores by generating synthetically complex molecules with diminished drug-likeness, and common representations can fail unexpectedly on standard medicinal chemistry motifs like aromatic heterocycles. All benchmark tasks, scoring environments, and data curation pipelines are open source to enable standardized evaluation of generative models on fragment-constrained, pose-validated molecular design.

## Abbreviations

A2C: advantage actor–critic
AHC: augmented Hill-climbing
AUC: area under the curve
BMS: Bristol-Myers Squibb
cLogP: calculated octanol–water partition coefficient
CLM: chemical language model
ETKDGv3: Experimental-Torsion Knowledge Distance Geometry version 3
EYR: effective yield rate
GPU: graphics processing unit
IQR: interquartile range
LE: ligand efficiency
MCS: maximum common substructure
mmCIF: macromolecular Crystallographic Information File
MMFF94s: Merck Molecular Force Field 94s
MW: molecular weight
PAINS: pan-assay interference compounds
PDB: Protein Data Bank
PDBQT: Protein Data Bank with Partial Charge (Q) and Atom Type (T)
PPO: proximal policy optimization
PPOD: proximal policy optimization with demonstrations
QED: quantitative estimate of drug-likeness
QSAR: quantitative structure–activity relationship
RL: reinforcement learning
RMSD: root-mean-square deviation
RNN: recurrent neural network
SA: synthetic accessibility
SAFE: Sequential Attachment-based Fragment Embedding
SAR: structure–activity relationship
SMARTS: SMILES arbitrary target specification
SMILES: simplified molecular input line entry system
TDC: Therapeutics Data Commons
UFF: Universal Force Field

## Data and Code Availability

The mockdock benchmark package is publicly available on GitHub (https://github.com/Popov-Lab-UNC/mockdock) and archived on Zenodo (https://doi.org/10.5281/zenodo.23021619). The package provides: (1) configuration files defining each benchmark task; (2) pre-built docking grids for all tasks; (3) the `MDOracle` Python class providing a standardized scoring interface; (4) the `MDEvaluator` class for post-hoc generative and chemical quality metric computation; and (5) data mining and docking preparation pipelines for generating new benchmarks. It is installable from source and requires only AutoDock-GPU as an external dependency for standard usage, with all other dependencies installed automatically. All accompanying experimental datasets, generative model benchmark runs, optimization trajectories, and post-hoc evaluation analyses are deposited on Zenodo (https://doi.org/10.5281/zenodo.23020188).

## Acknowledgments & Competing Interests

The authors acknowledge the Research Computing group at the University of North Carolina at Chapel Hill for providing computational resources. This work was supported by the Center for Integrative Chemical Biology and Drug Discovery at the UNC Eshelman School of Pharmacy. The authors thank Luna eve for illustration of the logo. The authors declare no competing interests.

## Declaration of AI Usage

During the preparation of this work, the authors used Gemini 3.8 Flash and Gemini 4 Argon (Google) to assist with editing manuscript text and writing and modifying LaTeX and Python code for figure generation and statistical analyses. All results, analyses, and text were reviewed and verified by the authors, who take full responsibility for the content of this manuscript.

