## Supplementary Information for "MOCKDOCK: A Practical Evaluation of Chemical Language Models in Structure-Based Drug Discovery"

#### Section S1. Data Mining Statistics

Table S1: Statistics of data mining, filtering, and dataset construction.

| Stage / Data Processing | Targets | PDB Structures | PDB–Ligand Pairs | Ligands | Documents / Assays |
|---|---|---|---|---|---|
| **I. Initial Data Retrieval** | | | | | |
| ChEMBL36 Human Single-Protein Targets | 5,820 | N/A | N/A | N/A | N/A |
| Cross-referencing Targets with PDB | 3,891 | 63,644 | N/A | N/A | N/A |
| Holo Structure Identification | 2,682 | 41,046 | 56,984 | 23,194 | N/A |
| **II. Drug-Likeness Filtering** | | | | | |
| Filtering for Drug-Like Properties | 1,847 | 27,798 | 30,470 | 18,527 | N/A |
| **III. Bioactivity Integration** | | | | | |
| Document Association & Filtering | 632 | 5,961 | 5,989 | 4,504 | 3,894 / 4,775 |
| **IV. MCS Analysis** | | | | | |
| Calculable MCS | 401 | 3,747 | 3,761 | 2,769 | 2,771 / 3,363 |
| **V. Additional Filtering** | | | | | |
| High-Quality MCS & 3.0 Å Resolution | 311 | 2,450 | 2,458 | 1,884 | 1,671 / 1,965 |

In addition to automated mining from ChEMBL, we manually curated an out-of-distribution benchmark targeting *Mycobacterium tuberculosis* phosphopantetheinyl transferase (PptT; PDB: 8GKF).[63] PptT is an essential bacterial enzyme lacking close homologs in humans, representing a high-priority antimicrobial target. Singh et al. reported a series of 60 raltitrexed-derived inhibitors with experimentally quantified intrabacterial bioactivities spanning 3.5 log units. We extracted this chemical series, matched the crystallographically confirmed quinazoline-core fragment constraint, and subjected the full cohort to identical standardized ligand preparation and quintuplicate docking replication.

#### Section S2. Replicate Runs and Benchmark Selections

To verify the statistical reproducibility of structure-based docking scores prior to establishing the final benchmarks, we performed replicate docking evaluations across the top 30 candidate systems identified from our large-scale screening campaign of 6,840 docking runs (Figure S1). Because stochastic conformational search in AutoDock-GPU can introduce non-deterministic variability across random seed initializations, evaluating score stability under repeated runs is essential for establishing reliable benchmark baselines.

Each candidate system was evaluated in quintuplicate ($N = 5$ independent runs) using randomized seeds with identical receptor grid maps and standardized ligand preparation. For each run, we quantified the Spearman rank correlation ($\rho$), Pearson linear correlation ($r$), coefficient of determination ($R^2$), and the percentage of compounds whose best-scoring docked pose satisfied the strict $\leq 2.0$ Å fragment-RMSD criterion. Table S2 reports the comprehensive replicate statistics (mean $\pm$ standard deviation across the five runs) for all 30 candidate systems and the manually curated PptT system, sorted by mean Spearman rank correlation.

From this replicate testing campaign, benchmark tasks were finalized based on three primary criteria:

1. **Strong rank correlation:** High negative Spearman rank correlation ($\rho \leq -0.73$), confirm-

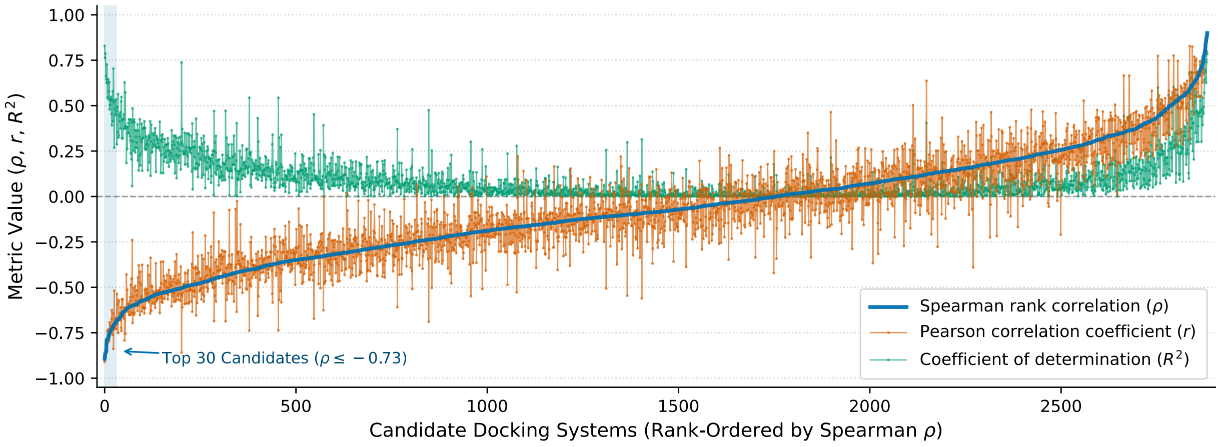


Figure S1: Distribution of structure–activity correlation and determination metrics across qualifying candidate docking systems. All 2,883 candidate target–assay–receptor configurations passing quality thresholds ($\geq 75\%$ fragment-RMSD adherence and $\geq 20$ matched active compounds) from the initial screening campaign of 6,840 docking runs are rank-ordered along the horizontal axis by Spearman rank correlation ($\rho$, solid blue curve). Corresponding Pearson correlation coefficients ($r$, orange) and coefficients of determination ($R^2$, green) are shown for each candidate system. The dashed horizontal line indicates zero correlation ($y = 0$). A shaded vertical band highlights the top 30 candidate systems ($\rho \leq -0.73$, left), which were advanced to quintuplicate replicate docking evaluation (Section S2 and Table S2) to evaluate conformational search stability and finalize the MOCKDOCK benchmark suite.

ing that lower docking scores consistently track higher biological potency across the chemical series.

2. **Replicate stability:** Low conformational search variance across the five independent runs, maintaining a standard deviation in Spearman $\rho \leq 0.03$.

3. **Pose recovery and score spread:** High structural pose reliability ($\geq 75\%$ pass rate, with four systems achieving $\geq 99\%$) alongside an adequate dynamic spread across the docking score distribution to provide discriminative optimization headroom.

Replicate analysis provided key discriminative power when selecting between alternative PDB structures or distinct assay series for the same biological target. For example:

- **PEPCK**: PDB 2GMV demonstrated higher rank correlation ($\rho = -0.80 \pm 0.02$, $100.0 \pm 0.0\%$ RMSD pass) and lower score variance compared to PDB 1NHX ($\rho = -0.77 \pm 0.02$, $100.0 \pm 0.0\%$).

- **ITK**: PDB 3QGW exhibited markedly tighter variance and higher pose pass rates ($\rho = -0.83 \pm 0.03$, $99.1 \pm 1.8\%$ RMSD pass) than PDB 3QGY ($\rho = -0.73 \pm 0.06$, $96.4 \pm 1.8\%$).

- **TTK**: PDB 3WZJ achieved substantially superior rank correlation ($\rho = -0.78 \pm 0.01$, $91.2 \pm 4.7\%$ RMSD pass) relative to PDB 3WZK ($\rho = -0.66 \pm 0.02$, $88.0 \pm 0.0\%$).

- **Fascin**: While both 6I18 and 6I10 displayed 100% pose pass rates ($\rho = -0.78$ and $-0.76$, respectively), targets with broader score spreads were prioritized.

Conformational search stability across the candidate systems is illustrated in Figure S2, while correlation scatter plots for the seven finalized benchmarks are shown in Figure S3.

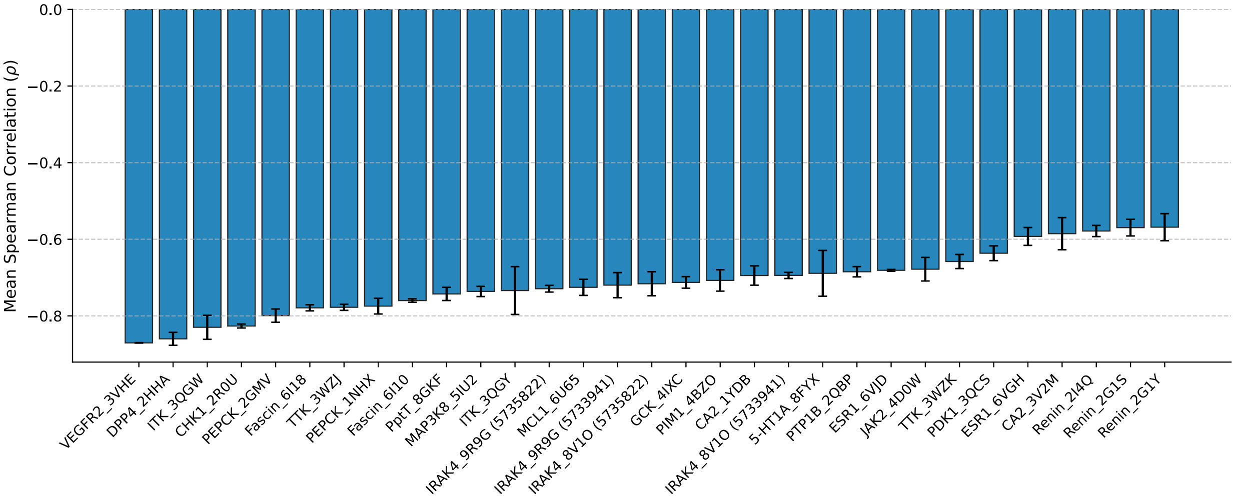


Figure S2: System performance stability bar plot across quintuplicate runs for the 30 candidate docking systems and the curated PptT benchmark, sorted in ascending order of mean Spearman rank correlation ($\rho$). Bars represent the mean Spearman $\rho$ across five independent AutoDock-GPU replicate runs with randomized seeds; error bars indicate $\pm 1$ standard deviation. Negative values confirm that lower (more favorable) predicted binding free energies consistently track higher experimental biological potency.

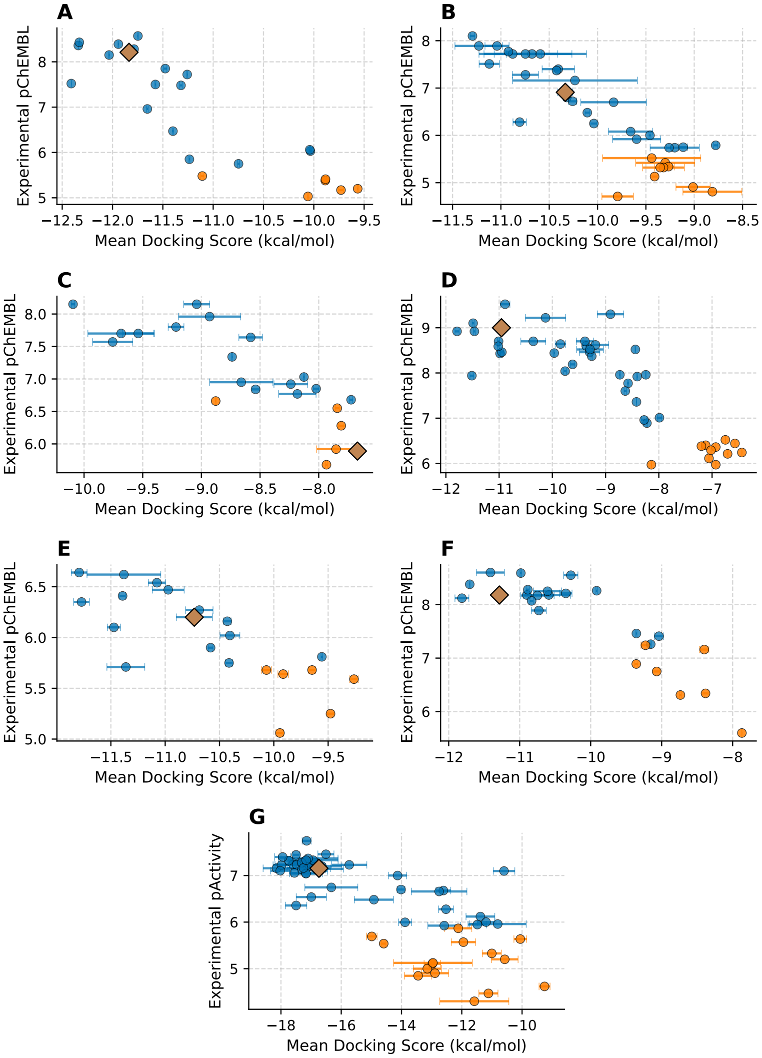


Figure S3: Correlation scatter plots of experimental bioactivity (pChEMBL or pActivity) versus mean AutoDock-GPU docking score across five replicate runs for each of the seven selected MOCK-DOCK benchmarks: (A) VEGFR2 (PDB: 3VHE; 24 compounds, Spearman $\rho = -0.87 \pm 0.00$), (B) DPP4 (PDB: 2HHA; 36 compounds, $\rho = -0.86 \pm 0.02$), (C) ITK (PDB: 3QGW; 22 compounds, $\rho = -0.83 \pm 0.03$), (D) CHK1 (PDB: 2R0U; 44 compounds, $\rho = -0.83 \pm 0.01$), (E) PEPCK (PDB: 2GMV; 21 compounds, $\rho = -0.80 \pm 0.02$), (F) TTK (PDB: 3WZJ; 25 compounds, $\rho = -0.78 \pm 0.01$), and (G) PptT (PDB: 8GKF; 60 compounds, $\rho = -0.74 \pm 0.02$). Horizontal error bars indicate $\pm 1$ standard deviation in docking score across the five independent runs with randomized seeds. Orange markers denote model-visible starting context (compounds at or below the 25th percentile of experimental potency); blue markers represent held-out validation analogs (upper 75th percentile); caramel diamonds indicate the co-crystallized reference crystal ligand.

Table S2: Comprehensive replicate statistics across the 30 candidate docking systems and the manually curated PptT benchmark tested in quintuplicate. Values represent mean ± standard deviation across 5 independent AutoDock-GPU replicate runs with randomized seeds. Bold rows indicate the seven final benchmarks selected for MOCKDOCK.

| Target | ChEMBL ID | Assay ID | PDB ID | # Cmpds | Spearman $\rho$ | Pearson $r$ | $R^2$ | % Passed RMSD |
|---|---|---|---|---|---|---|---|---|
| **VEGFR2** | CHEMBL279 | CHEMBL1250641 | 3VHE | 24 | −0.87 ± 0.00 | −0.87 ± 0.00 | 0.76 ± 0.00 | 100.0 ± 0.0 |
| **DPP4** | CHEMBL284 | CHEMBL856512 | 2HHA | 36 | −0.86 ± 0.02 | −0.86 ± 0.02 | 0.74 ± 0.03 | 100.0 ± 0.0 |
| **ITK** | CHEMBL2959 | CHEMBL1768448 | 3QGW | 22 | −0.83 ± 0.03 | −0.81 ± 0.02 | 0.66 ± 0.03 | 99.1 ± 1.8 |
| **CHK1** | CHEMBL4630 | CHEMBL924433 | 2R0U | 44 | −0.83 ± 0.01 | −0.85 ± 0.01 | 0.72 ± 0.01 | 76.8 ± 2.7 |
| **PEPCK** | CHEMBL2911 | CHEMBL889299 | 2GMV | 21 | −0.80 ± 0.02 | −0.76 ± 0.03 | 0.58 ± 0.04 | 100.0 ± 0.0 |
| Fascin | CHEMBL4523304 | CHEMBL4401536 | 6I18 | 22 | −0.78 ± 0.01 | −0.74 ± 0.01 | 0.54 ± 0.01 | 100.0 ± 0.0 |
| **TTK** | CHEMBL3983 | CHEMBL3411333 | 3WZJ | 25 | −0.78 ± 0.01 | −0.88 ± 0.00 | 0.77 ± 0.00 | 91.2 ± 4.7 |
| PEPCK | CHEMBL2911 | CHEMBL889299 | 1NHX | 21 | −0.77 ± 0.02 | −0.73 ± 0.03 | 0.53 ± 0.04 | 100.0 ± 0.0 |
| Fascin | CHEMBL4523304 | CHEMBL4401536 | 6I10 | 22 | −0.76 ± 0.00 | −0.76 ± 0.00 | 0.58 ± 0.01 | 100.0 ± 0.0 |
| **PptT** | Curated | Curated | 8GKF | 60 | −0.74 ± 0.02 | −0.77 ± 0.01 | 0.60 ± 0.02 | 93.0 ± 1.6 |
| MAP3K8 | CHEMBL4899 | CHEMBL3854930 | 5IU2 | 23 | −0.74 ± 0.01 | −0.70 ± 0.01 | 0.49 ± 0.02 | 100.0 ± 0.0 |
| ITK | CHEMBL2959 | CHEMBL1768448 | 3QGY | 22 | −0.73 ± 0.06 | −0.72 ± 0.04 | 0.52 ± 0.05 | 96.4 ± 1.8 |
| IRAK4 | CHEMBL3778 | CHEMBL5735822 | 9R9G | 22 | −0.73 ± 0.01 | −0.72 ± 0.01 | 0.52 ± 0.01 | 100.0 ± 0.0 |
| MCL1 | CHEMBL4361 | CHEMBL4344313 | 6U65 | 27 | −0.73 ± 0.02 | −0.66 ± 0.02 | 0.43 ± 0.03 | 96.3 ± 2.3 |
| IRAK4 | CHEMBL3778 | CHEMBL5733941 | 9R9G | 22 | −0.72 ± 0.03 | −0.70 ± 0.01 | 0.50 ± 0.02 | 100.0 ± 0.0 |
| IRAK4 | CHEMBL3778 | CHEMBL5735822 | 8V1O | 22 | −0.72 ± 0.03 | −0.68 ± 0.03 | 0.46 ± 0.04 | 100.0 ± 0.0 |
| GCK | CHEMBL3820 | CHEMBL3226993 | 4IXC | 27 | −0.71 ± 0.02 | −0.72 ± 0.04 | 0.53 ± 0.06 | 100.0 ± 0.0 |
| PIM1 | CHEMBL2147 | CHEMBL3301295 | 4BZO | 35 | −0.71 ± 0.03 | −0.70 ± 0.01 | 0.49 ± 0.02 | 77.7 ± 4.2 |
| CA2 | CHEMBL205 | CHEMBL3766368 | 1YDB | 25 | −0.69 ± 0.03 | −0.57 ± 0.04 | 0.32 ± 0.04 | 96.0 ± 2.5 |
| IRAK4 | CHEMBL3778 | CHEMBL5733941 | 8V1O | 22 | −0.69 ± 0.01 | −0.67 ± 0.04 | 0.45 ± 0.05 | 100.0 ± 0.0 |
| 5-HT1A | CHEMBL214 | CHEMBL868481 | 8FYX | 25 | −0.69 ± 0.06 | −0.66 ± 0.05 | 0.44 ± 0.07 | 92.8 ± 4.7 |
| PTP1B | CHEMBL335 | CHEMBL896126 | 2QBP | 46 | −0.68 ± 0.01 | −0.70 ± 0.01 | 0.48 ± 0.01 | 98.7 ± 1.7 |
| ESR1 | CHEMBL206 | CHEMBL679891 | 6VJD | 29 | −0.68 ± 0.00 | −0.64 ± 0.01 | 0.41 ± 0.01 | 84.8 ± 1.7 |
| JAK2 | CHEMBL2971 | CHEMBL3404501 | 4D0W | 25 | −0.68 ± 0.03 | −0.65 ± 0.03 | 0.43 ± 0.04 | 80.0 ± 2.5 |
| TTK | CHEMBL3983 | CHEMBL3411333 | 3WZK | 25 | −0.66 ± 0.02 | −0.81 ± 0.02 | 0.65 ± 0.03 | 88.0 ± 0.0 |
| PDK1 | CHEMBL2534 | CHEMBL1768778 | 3QCS | 48 | −0.64 ± 0.02 | −0.67 ± 0.01 | 0.45 ± 0.02 | 75.8 ± 2.8 |
| ESR1 | CHEMBL206 | CHEMBL679891 | 6VGH | 29 | −0.59 ± 0.02 | −0.52 ± 0.02 | 0.27 ± 0.02 | 83.4 ± 2.6 |
| CA2 | CHEMBL205 | CHEMBL4822377 | 3V2M | 22 | −0.59 ± 0.04 | −0.56 ± 0.03 | 0.32 ± 0.04 | 86.4 ± 0.0 |
| Renin | CHEMBL286 | CHEMBL898576 | 2I4Q | 43 | −0.58 ± 0.01 | −0.59 ± 0.01 | 0.34 ± 0.01 | 79.1 ± 0.0 |
| Renin | CHEMBL286 | CHEMBL898576 | 2G1S | 43 | −0.57 ± 0.02 | −0.59 ± 0.02 | 0.35 ± 0.02 | 75.3 ± 1.1 |
| Renin | CHEMBL286 | CHEMBL898576 | 2G1Y | 43 | −0.57 ± 0.04 | −0.61 ± 0.03 | 0.38 ± 0.04 | 78.6 ± 0.9 |

### Section S3. Ligand and Receptor Preparation Pipelines

#### Crystallographic Receptor Extraction and Hydrogenation

For each benchmark target, crystallographic coordinates were retrieved in mmCIF format from the Protein Data Bank (RCSB PDB) using ProDy[55] or direct HTTP access. Structures were parsed retaining all alternate location records. The co-crystallized reference ligand was identified by residue name, and the primary alternate location token was determined (favoring blank indicators where available). To maintain the physiological integrity of the active site, all protein chains having any heavy atom within 5.0 Å Euclidean distance of the reference ligand were retained, while non-protein heteroatoms, crystallographic water molecules, and extraneous chains were removed.

Hydrogen atoms were added to the cleaned receptor using Reduce2 (`mmtbx.reduce2`).[56,57] Reduce2 automatically optimizes hydrogen-bonding networks by reorienting hydroxyl and thiol rotamers, determining optimal histidine tautomeric states and protonation, and performing $180^\circ$ flips of asparagine and glutamine side chains to alleviate steric overlap and maximize electrostatic complementarity.

#### Receptor Grid Generation and AutoGrid4 Parameters

Receptor PDBQT files and AutoGrid4 grid parameter files (GPF) were prepared using Meeko's `mk_prepare_receptor.py`.[58] Partial charges were assigned using Gasteiger–Marsili empirical charges,[79] and non-polar hydrogens were merged into their parent heavy atoms. The docking grid box was centered dynamically on the geometric center of the co-crystallized reference ligand and constructed with an enveloping box encompassing all ligand heavy atoms plus a 5.0 Å padding buffer along each Cartesian axis. Affinity potential grid maps were calculated using AutoGrid4[45] with standard AutoDock atom types (C, A, N, NA, OA, S, SA, Cl, F, Br, I, P, HD) at a uniform grid spacing of 0.375 Å.

#### Ligand Ionization, 3D Embedding, and Energy Minimization

Ligands evaluated by MOCKDOCK—both experimental reference series and computationally generated SMILES—underwent a standardized ligand preparation protocol:

1. **Tautomer and Protonation**: Input SMILES were processed using MolScrub[59] to enumerate plausible tautomeric and ionization states within pH 6.4–8.4 (capped at 16 states per molecule).

2. **Explicit Hydrogenation**: Explicit hydrogen atoms matching each enumerated state were added using RDKit.[54]

3. **3D Conformer Generation**: Three-dimensional coordinates were embedded using RDKit's ETKDGv3 algorithm[60] with a fixed random seed (42) and small-ring torsion angle sampling enabled. If initial distance geometry embedding failed, embedding was retried with random coordinate initialization.

4. **Force Field Minimization**: Embedded conformations were energy-minimized using the Merck Molecular Force Field (MMFF94s variant)[61] with a maximum of 200 iterations and a non-bonded cutoff of 100.0 Å. For molecules containing elements unsupported by MMFF94s, minimization fell back to the Universal Force Field (UFF).[62]

5. **PDBQT Conversion**: Energy-minimized conformers were converted to PDBQT format using Meeko[58] to identify rotatable bonds, merge non-polar hydrogens, and assign AutoDock atom types and partial charges, writing up to 32 setups per molecule (representing up to 16 tautomer/ionization states with up to two stereochemical or conformer variants each).

##### AutoDock-GPU Docking and Pose Evaluation Protocol

Docking simulations were executed using AutoDock-GPU[32] leveraging OpenMP and CUDA parallelization. For each prepared ligand setup, AutoDock-GPU executed 10 independent Lamarckian Genetic Algorithm runs.

Pose accuracy was assessed using symmetry-aware root-mean-square deviation (RMSD) calculated over all heavy atoms belonging to the conserved MCS fragment between the docked pose and the co-crystallized reference crystal structure. A strict 2.0 Å RMSD threshold was enforced. If one or more docked poses passed this threshold, the lowest-energy passing pose was assigned as the final docking energy; if no poses satisfied the threshold, the compound received a normalized score of 0.0.

#### Section S4. Chemical Language Model Implementations & Hyperparameters

All generative models were evaluated under an identical budget of 1,000 oracle queries per run across five independent replicates ($N = 5$) for each task. Models were obtained from their official open-source repositories and configured with standardized sampling parameters, explicit fragment constraints, and anti-cheat accounting to ensure comparability.

##### ACEGEN Framework

ACEGEN[33] (`https://github.com/acellera/acegen-open`) is an open-source reinforcement learning toolkit for generative chemistry built on TorchRL.[80] ACEGEN models utilize a Gated Recurrent Unit (GRU) autoregressive architecture pretrained for next-token SMILES prediction on ChEMBL (1.6M compounds) and ZINC[77] datasets. Fragment constraints are enforced using PromptSMILES,[12] which rearranges the fragment SMILES to the prompt head of the generation string.

We evaluated six policy optimization variants: Advantage Actor–Critic (A2C[67]), Augmented Hill-Climbing (AHC[68]), Proximal Policy Optimization (PPO[69]), PPO with Demonstrations (PPOD[70]), REINFORCE,[71] and REINVENT.[72,73] The effective generation batch size was standardized across all ACEGEN experiment templates to `num_envs` = 64. An initial warmup phase pre-scored reference weak binders from the model-visible set (`--n-warmup` 25, scoring all available weak binders up to 25; 5–15 compounds across tasks) to establish baseline context.

##### LibINVENT (REINVENT4)

LibINVENT[11] is a scaffold-decoration model within the REINVENT4 framework[34] (`https://github.com/MolecularAI/REINVENT4`). LibINVENT employs an RNN sequence-to-sequence encoder–decoder architecture. The prior is trained on ChEMBL compounds sliced into scaffold–decoration pairs using reaction-based SMIRKS rules (e.g., amide couplings, alkylations, Suzuki couplings). The conserved MCS fragment annotated with attachment dummy atoms (`[*]`) serves as the scaffold prompt. For benchmarking, sequence-level deduplication was disabled (`unique_sequences = false`) so every generated SMILES consumes budget. Stage termination was set to null (`termination = "null"`), stopping execution via a budget check once 1,000 oracle queries were reached. Generation used a batch size of 64 with reference weak binders pre-scored during warmup (up to 25 compounds), and normalized docking scores ($\text{norm\_score} \geq 0$) were mapped to agent rewards via $\text{norm\_score}/(1 + \text{norm\_score})$ for uncapped runs or clipped to $[0, 1]$ for capped runs.

##### GenMol

GenMol[35] (`https://github.com/NVIDIA-Digital-Bio/genmol`) is a masked discrete diffusion model built on a bidirectional transformer (BERT)[81] backbone. GenMol operates on Sequential Attachment-based Fragment Embedding (SAFE)[4] representations, treating molecules as sequences of BRICS fragments.[76] Pretraining was done on ZINC[77] and UniChem.[78] Generation proceeds via iterative parallel decoding, unmasking tokens based on confidence scores.

GenMol generation was executed inside an Apptainer container using `generate.py` in fragment elaboration mode (`-mode frag` with the target scaffold passed via `-scaffold`). Candidate SMILES emitted from the container were captured via subprocess piping and scored in the host environment. Internal filtering was bypassed so all emitted molecules consumed budget.

##### InVirtuoGen

InVirtuoGen[36] (`https://github.com/invirtuolabs/InVirtuoGen_results`) is a continuous-time discrete flow generative model utilizing a diffusion transformer architecture. InVirtuoGen operates on an extended SAFE representation with randomized fragment permutations. Pretrained on the same ZINC and UniChem datasets as GenMol, optimization combines a genetic algorithm with discrete-flow PPO. InVirtuoGen communicates with MOCKDOCK via a local TCP socket server. Internal pre-filtering and deduplication routines were disabled so all generated candidates and mutations were charged against the 1,000-oracle budget. Scaffold fragments were tokenized using attachment notations (`[i*]`) and prepended to crossover prompts. Sampling used a time step $dt = 0.01$, guidance parameter $\eta = 999$, population size 10, and batch size 64.

#### Section S5. Inference Details of MolSkill, STOPLIGHT, and AiZynthFinder

Independent chemical quality evaluations were conducted on all molecules within the Effective Yield Rate (EYR) set as well as the experimental reference chemical series for each benchmark through dedicated scoring scripts.

##### MolSkill

MolSkill[48] (`https://github.com/microsoft/molskill`) is a deep learning model that quantifies medicinal chemist preference. Pretrained on pairwise compound preference choices recorded by medicinal chemists, MolSkill scores molecular structures based on overall cleanliness and synthetic tractability. Scoring was executed in batches of 64 molecules in the `molskill` conda environment. MolSkill outputs a continuous scalar score where lower values correspond to higher chemist preference.

##### STOPLIGHT

STOPLIGHT[49] (`https://github.com/jimmyjbling/Stoplight`) profiles compounds across 23 physicochemical, assay interference, and ADMET liabilities, including lipophilicity (ALogP), aqueous solubility (ESOL),[82] polar surface area, colloidal aggregation, luciferase inhibition, cell permeability, and clearance. STOPLIGHT was executed using persistent background worker daemons communicating via JSON IPC, recording the composite `OverallScore` for each compound as a continuous penalty metric where lower values indicate fewer predicted liabilities.

##### AiZynthFinder

AiZynthFinder[50] (`https://github.com/MolecularAI/aizynthfinder`) is an open-source retrosynthetic planning tool that uses Monte Carlo Tree Search (MCTS) guided by neural network expansion policies. Retrosynthetic search was configured using the single USPTO rollout expansion policy (`full_uspto_03_05_19_rollout_policy.hdf5` with `full_uspto_03_05_19_unique_templates.hdf5`) trained on the USPTO reaction dataset,[83] the strict filter policy (`filter_policy_strict.hdf5`) to discard chemically implausible disconnections, and the ZINC[77] commercial building block stock (`zinc_stock_17_04_20.hdf5`). MCTS used a maximum search time of 30 s per molecule, a limit of 100 iterations, a maximum reaction search depth of 8 steps, and `return_first: false` so search continued until the time or iteration limit was reached. Retrosynthetic feasibility was quantified by the AiZynthFinder `state score` of the top-ranked synthesis tree, ranging continuously from 0.0 (no viable synthetic route found to commercial precursors) to 1.0 (fully resolved route to catalog building blocks with high reaction confidence).

#### Section S6. Supplementary Sampling Metrics

To complement the primary generative quality metrics presented in Figure 3 (Chemical Validity, Structural Uniqueness, Fragment-adherence, and Effective Yield Rate), Tables S3 and S4 report complete benchmark breakdowns for Novelty and Medicinal Chemistry filter pass rate across five independent replicate runs.

**Novelty** (Table S3) is defined as the fraction of unique valid molecules absent from the model-visible set. Across all architectures and benchmarks, Novelty remains exceptionally high ($1.00 \pm 0.00$ across nearly all targets). Lower mean novelty values observed for select ACEGEN models on PptT and VEGFR2 directly reflect the PromptSMILES aromatic ring boundary fragmentation failure, which causes validity collapse (often yielding fewer than five valid molecules in a run).

**Medicinal Chemistry Pass Rate** (Table S4) measures the fraction of molecules that satisfy validity, uniqueness, novelty, and MCS fragment-adherence while successfully passing physicochemical filters (molecular weight 100–700 Da, cLogP $\in [-3.0, 6.5]$, and $\leq 10$ rotatable bonds) and structural alert screens (PAINS[64] and BMS[65]). Filter pass rates remain consistently high across all nine evaluated architectures and seven benchmark targets ($\geq 0.77$ across qualifying runs, averaging $> 0.90$, with A2C on VEGFR2 at $0.63 \pm 0.41$ due to $N \leq 5$), indicating that fragment-constrained optimization does not inherently generate elevated rates of toxic or non-drug-like structural alerts.

Table S3: Novelty across seven MOCKDOCK tasks for tested chemical language models. Entries report the mean $\pm$ standard deviation across five independent runs.

| Target | A2C | AHC | PPO | PPOD | REINFORCE | REINVENT | LibINVENT | GenMol | InVirtuoGen |
|---|---|---|---|---|---|---|---|---|---|
| CHK1 | $1.00 \pm 0.00$ | $1.00 \pm 0.00$ | $0.99 \pm 0.01$ | $1.00 \pm 0.00$ | $1.00 \pm 0.00$ | $1.00 \pm 0.00$ | $1.00 \pm 0.00$ | $1.00 \pm 0.00$ | $1.00 \pm 0.00$ |
| DPP4 | $1.00 \pm 0.00$ | $1.00 \pm 0.00$ | $1.00 \pm 0.00$ | $1.00 \pm 0.00$ | $1.00 \pm 0.00$ | $1.00 \pm 0.00$ | $1.00 \pm 0.00$ | $1.00 \pm 0.00$ | $1.00 \pm 0.00$ |
| ITK | $1.00 \pm 0.00$ | $1.00 \pm 0.00$ | $1.00 \pm 0.00$ | $1.00 \pm 0.00$ | $1.00 \pm 0.00$ | $1.00 \pm 0.00$ | $1.00 \pm 0.00$ | $1.00 \pm 0.00$ | $1.00 \pm 0.00$ |
| PEPCK | $1.00 \pm 0.00$ | $1.00 \pm 0.00$ | $1.00 \pm 0.00$ | $1.00 \pm 0.00$ | $1.00 \pm 0.00$ | $1.00 \pm 0.00$ | $1.00 \pm 0.00$ | $1.00 \pm 0.00$ | $1.00 \pm 0.00$ |
| PptT | $0.46 \pm 0.39$ | $0.43 \pm 0.34$ | $0.35 \pm 0.27$ | $0.31 \pm 0.23$ | $0.28 \pm 0.12$ | $0.72 \pm 0.29$ | $1.00 \pm 0.00$ | $1.00 \pm 0.00$ | $1.00 \pm 0.00$ |
| TTK | $1.00 \pm 0.00$ | $1.00 \pm 0.00$ | $1.00 \pm 0.00$ | $1.00 \pm 0.00$ | $1.00 \pm 0.00$ | $1.00 \pm 0.00$ | $1.00 \pm 0.00$ | $1.00 \pm 0.00$ | $1.00 \pm 0.00$ |
| VEGFR2 | $0.80 \pm 0.45$ | $1.00 \pm 0.00$ | $1.00 \pm 0.00$ | $1.00 \pm 0.00$ | $1.00 \pm 0.00$ | $1.00 \pm 0.00$ | $1.00 \pm 0.00$ | $1.00 \pm 0.00$ | $1.00 \pm 0.00$ |

Table S4: Medicinal chemistry filter pass rate across seven MOCKDOCK tasks for tested chemical language models. Entries report the mean $\pm$ standard deviation across five independent runs among valid, unique, novel, and fragment-adherent molecules.

| Target | A2C | AHC | PPO | PPOD | REINFORCE | REINVENT | LibINVENT | GenMol | InVirtuoGen |
|---|---|---|---|---|---|---|---|---|---|
| CHK1 | $0.96 \pm 0.02$ | $0.96 \pm 0.01$ | $0.93 \pm 0.04$ | $0.96 \pm 0.02$ | $0.96 \pm 0.01$ | $0.97 \pm 0.01$ | $0.87 \pm 0.02$ | $0.85 \pm 0.06$ | $0.87 \pm 0.14$ |
| DPP4 | $0.95 \pm 0.01$ | $0.96 \pm 0.01$ | $0.94 \pm 0.02$ | $0.96 \pm 0.01$ | $0.97 \pm 0.00$ | $0.97 \pm 0.00$ | $0.94 \pm 0.04$ | $0.89 \pm 0.04$ | $0.94 \pm 0.07$ |
| ITK | $0.96 \pm 0.01$ | $0.95 \pm 0.01$ | $0.97 \pm 0.00$ | $0.96 \pm 0.01$ | $0.97 \pm 0.00$ | $0.97 \pm 0.00$ | $0.91 \pm 0.03$ | $0.84 \pm 0.10$ | $0.85 \pm 0.06$ |
| PEPCK | $0.95 \pm 0.01$ | $0.93 \pm 0.02$ | $0.96 \pm 0.01$ | $0.96 \pm 0.01$ | $0.94 \pm 0.01$ | $0.94 \pm 0.02$ | $0.86 \pm 0.04$ | $0.86 \pm 0.01$ | $0.91 \pm 0.05$ |
| PptT | $0.92 \pm 0.18$ | $0.99 \pm 0.02$ | $0.99 \pm 0.02$ | $0.98 \pm 0.04$ | $1.00 \pm 0.00$ | $0.99 \pm 0.01$ | $0.81 \pm 0.03$ | $0.88 \pm 0.02$ | $0.90 \pm 0.05$ |
| TTK | $0.95 \pm 0.02$ | $0.92 \pm 0.01$ | $0.96 \pm 0.01$ | $0.95 \pm 0.01$ | $0.91 \pm 0.01$ | $0.91 \pm 0.01$ | $0.88 \pm 0.02$ | $0.90 \pm 0.02$ | $0.83 \pm 0.03$ |
| VEGFR2 | $0.63 \pm 0.41$ | $0.90 \pm 0.02$ | $0.95 \pm 0.04$ | $0.99 \pm 0.02$ | $0.91 \pm 0.05$ | $0.90 \pm 0.06$ | $0.77 \pm 0.03$ | $0.86 \pm 0.02$ | $0.86 \pm 0.08$ |

#### Section S7. Supplementary Optimization Metrics

**Average Top-10** is the mean normalized score of the 10 highest-scoring unique molecules at the end of each run. **AUC Top-10** is the area under the curve of the running top-10 mean score versus oracle call number, capturing sample efficiency throughout the optimization trajectory. To ensure that sample efficiency reflects structural discovery rather than mode collapse, the running top-10 buffer exclusively tracks unique molecules discovered up to that oracle call; redundant proposals of an existing molecule do not consume multiple slots in the buffer.

Tables S5 and S6 report filtered Average Top-10 and AUC Top-10 scores, respectively, as mean ± SD across five replicate runs. Average Top-100 results are reported in Table 3. Optimization trajectories across targets are visualized in Figure S4, and comparative analyses of Capped versus Uncapped score normalization schemes are presented in Figure S5.

Table S5: Average Top-10 performance across seven MOCKDOCK tasks for tested chemical language models. Entries report the mean ± standard deviation across five independent runs.

| **Target** | **A2C** | **AHC** | **PPO** | **PPOD** | **REINFORCE** | **REINVENT** | **LibINVENT** | **GenMol** | **InVirtuoGen** |
| --- | --- | --- | --- | --- | --- | --- | --- | --- | --- |
| CHK1 | 0.78 ± 0.05 | 0.87 ± 0.04 | 0.73 ± 0.04 | 0.83 ± 0.11 | 0.89 ± 0.04 | 0.90 ± 0.04 | **1.00 ± 0.00** | 0.99 ± 0.01 | 0.57 ± 0.16 |
| DPP4 | **1.00 ± 0.00** | **1.00 ± 0.00** | 0.98 ± 0.03 | 1.00 ± 0.00 | 1.00 ± 0.01 | 1.00 ± 0.01 | 0.57 ± 0.42 | 0.87 ± 0.10 | 0.66 ± 0.30 |
| ITK | **1.00 ± 0.00** | **1.00 ± 0.00** | **1.00 ± 0.00** | **1.00 ± 0.00** | **1.00 ± 0.00** | **1.00 ± 0.00** | **1.00 ± 0.00** | 0.96 ± 0.08 | 0.61 ± 0.13 |
| PEPCK | **1.00 ± 0.00** | **1.00 ± 0.00** | **1.00 ± 0.00** | **1.00 ± 0.00** | **1.00 ± 0.00** | **1.00 ± 0.00** | **1.00 ± 0.00** | 1.00 ± 0.00 | 0.89 ± 0.24 |
| PptT | 0.47 ± 0.02 | 0.47 ± 0.00 | 0.46 ± 0.01 | 0.49 ± 0.04 | 0.45 ± 0.03 | 0.48 ± 0.01 | **0.83 ± 0.09** | 0.40 ± 0.05 | 0.30 ± 0.14 |
| TTK | 0.85 ± 0.07 | 0.86 ± 0.04 | 0.92 ± 0.04 | 0.94 ± 0.05 | 0.85 ± 0.05 | 0.85 ± 0.03 | **1.00 ± 0.00** | 0.74 ± 0.06 | 0.61 ± 0.04 |
| VEGFR2 | 0.00 ± 0.00 | 0.00 ± 0.00 | 0.01 ± 0.02 | 0.01 ± 0.02 | 0.00 ± 0.00 | 0.00 ± 0.00 | **1.00 ± 0.00** | 0.92 ± 0.05 | 0.54 ± 0.37 |
| Sum | 5.10 | 5.20 | 5.10 | 5.27 | 5.19 | 5.22 | **6.41** | 5.88 | 4.17 |
| Rank | 8 | 5 | 7 | 3 | 6 | 4 | **1** | 2 | 9 |

Table S6: AUC Top-10 performance across seven MOCKDOCK tasks for tested chemical language models. Entries report the mean ± standard deviation across five independent runs.

| **Target** | **A2C** | **AHC** | **PPO** | **PPOD** | **REINFORCE** | **REINVENT** | **LibINVENT** | **GenMol** | **InVirtuoGen** |
| --- | --- | --- | --- | --- | --- | --- | --- | --- | --- |
| CHK1 | 0.71 ± 0.06 | 0.66 ± 0.03 | 0.61 ± 0.04 | 0.67 ± 0.10 | 0.67 ± 0.02 | 0.68 ± 0.01 | **0.92 ± 0.01** | 0.83 ± 0.04 | 0.46 ± 0.09 |
| DPP4 | **0.90 ± 0.04** | 0.83 ± 0.02 | 0.85 ± 0.04 | 0.87 ± 0.01 | 0.82 ± 0.03 | 0.82 ± 0.02 | 0.31 ± 0.32 | 0.65 ± 0.10 | 0.43 ± 0.23 |
| ITK | **0.94 ± 0.01** | 0.86 ± 0.01 | 0.92 ± 0.02 | 0.91 ± 0.01 | 0.86 ± 0.02 | 0.86 ± 0.01 | 0.90 ± 0.05 | 0.80 ± 0.11 | 0.52 ± 0.14 |
| PEPCK | 0.98 ± 0.00 | 0.95 ± 0.01 | 0.97 ± 0.00 | 0.97 ± 0.01 | 0.95 ± 0.01 | 0.95 ± 0.00 | **0.99 ± 0.00** | 0.94 ± 0.02 | 0.73 ± 0.37 |
| PptT | 0.46 ± 0.02 | 0.46 ± 0.00 | 0.46 ± 0.01 | 0.46 ± 0.01 | 0.45 ± 0.03 | 0.47 ± 0.01 | **0.53 ± 0.14** | 0.31 ± 0.04 | 0.24 ± 0.10 |
| TTK | 0.71 ± 0.09 | 0.62 ± 0.03 | 0.75 ± 0.05 | 0.75 ± 0.07 | 0.63 ± 0.04 | 0.63 ± 0.03 | **0.87 ± 0.04** | 0.55 ± 0.12 | 0.53 ± 0.06 |
| VEGFR2 | 0.00 ± 0.00 | 0.00 ± 0.00 | 0.00 ± 0.01 | 0.01 ± 0.01 | 0.00 ± 0.00 | 0.00 ± 0.00 | **0.84 ± 0.07** | 0.58 ± 0.08 | 0.41 ± 0.28 |
| Sum | 4.70 | 4.38 | 4.56 | 4.64 | 4.36 | 4.40 | **5.35** | 4.68 | 3.33 |
| Rank | 2 | 7 | 5 | 4 | 8 | 6 | **1** | 3 | 9 |

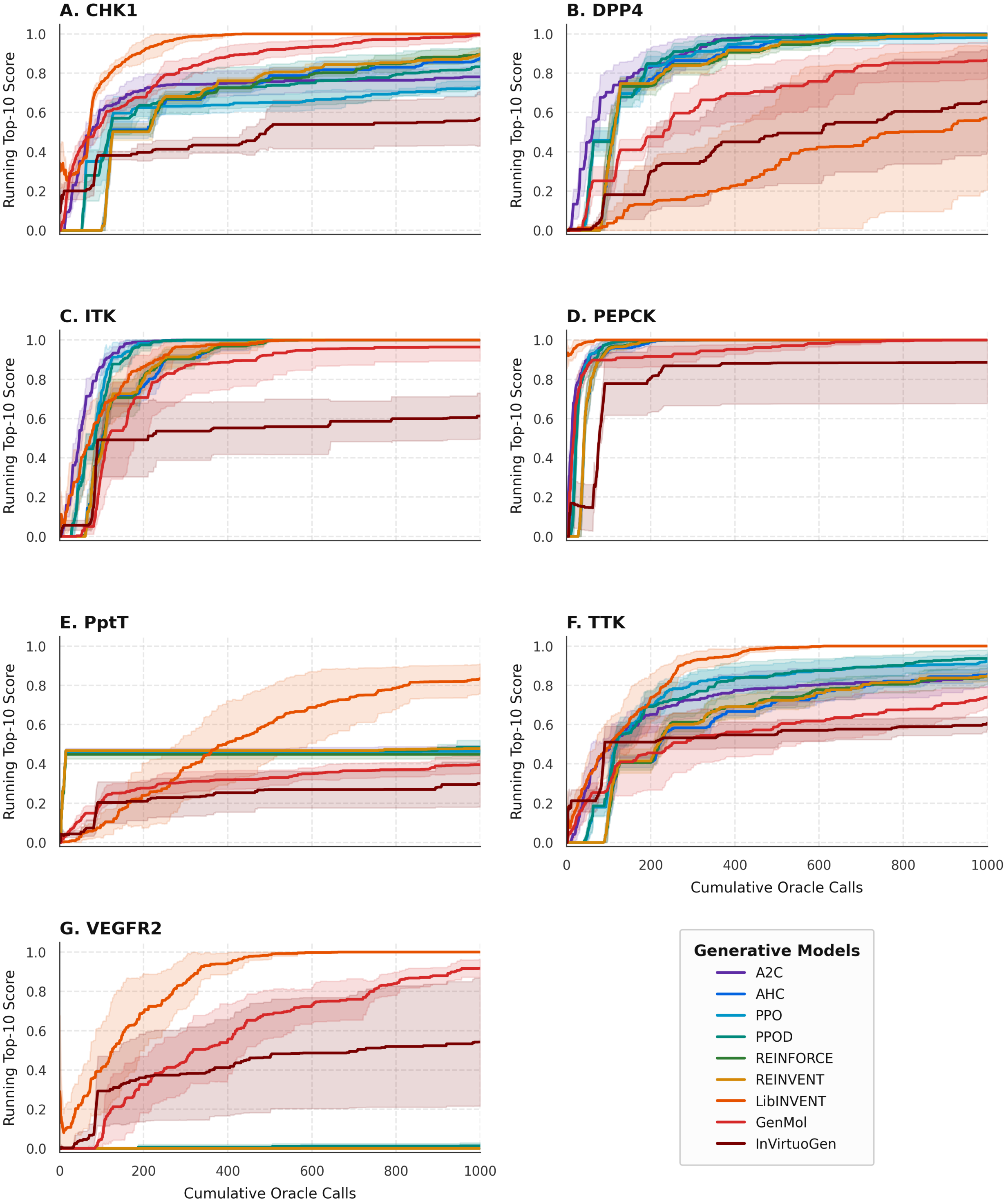


Figure S4: Optimization trajectories across the seven benchmark targets for nine generative chemical language models. Running mean of Top-10 scores is plotted against cumulative oracle calls up to the 1,000-query budget. Shaded error bands represent 95% confidence intervals across five independent replicate runs. (A) CHK1; (B) DPP4; (C) ITK; (D) PEPCK; (E) PptT; (F) TTK; and (G) VEGFR2.

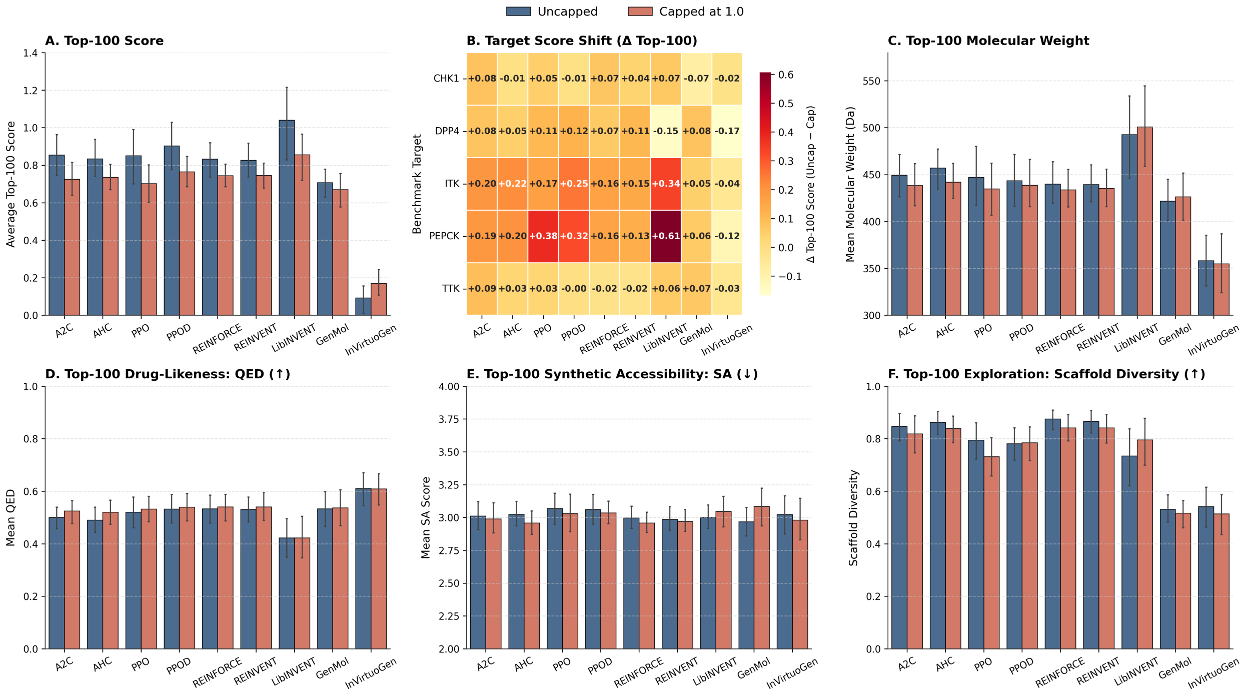


Figure S5: Comparative evaluation of Uncapped vs. Capped score normalization schemes on the Top-100 highest-scoring unique valid molecules per run across five high-yield targets (CHK1, DPP4, ITK, PEPCK, TTK). (A) Average Top-100 normalized score across models. LibINVENT is the only architecture whose macro average exceeds 1.0 under uncapped optimization ($1.04 \pm 0.09$ vs. $0.86 \pm 0.08$ capped). (B) Score shift heatmap ($\Delta$Top-100 = Uncapped $-$ Capped). Uncapped optimization allows models to surpass 1.0 on PEPCK (up to 1.61) and ITK (up to 1.33) across all RL architectures and LibINVENT, as well as CHK1 and TTK for LibINVENT. The negative shift for LibINVENT on DPP4 ($-0.15$) stems from replicate optimization stalls on DPP4. (C) Top-100 mean molecular weight (Da). (D) Top-100 Drug-likeness (QED, $\uparrow$; mean across valid top-100 molecules). (E) Top-100 Synthetic Accessibility (SA, $\downarrow$). (F) Top-100 Murcko scaffold diversity[84] ($\uparrow$).

#### Section S8. Supplementary Chemical Quality Metrics

**Detailed Statistical Evaluation Methodology.** To statistically quantify distributional differences between generated and experimental reference molecules, we evaluated each cohort on the Effective Yield Rate (EYR) set. Because chemical property metrics are non-normal and exhibit bounded or skewed profiles, we applied two non-parametric tests:

1. **Wasserstein Distance ($W_1$, Earth Mover's Distance):** Quantifies the minimum transportation work required to map the empirical distribution of generated compounds $u$ onto the reference distribution $v$:

   $$W_1(u, v) = \int_{-\infty}^{+\infty} |U(x) - V(x)| \, dx \tag{1}$$

   where $U(x)$ and $V(x)$ are the respective empirical cumulative distribution functions. $W_1$ is expressed in the natural physical units of each metric, providing an absolute scale of distributional shift.

2. **Mann-Whitney $U$ Test and Cliff's Delta ($\delta$):**[74] Measures the degree of stochastic dominance between generated and reference distributions:

   $$\delta = \frac{2U}{n_{\text{gen}} n_{\text{ref}}} - 1 = P(X > Y) - P(X < Y) \tag{2}$$

   Cliff's Delta is bounded in $[-1, 1]$ and unit-free. A positive $\delta$ indicates that generated molecules systematically score higher than reference compounds; negative indicates lower.

To prevent small-sample distortions, individual runs generating fewer than $N_{\min} = 10$ EYR molecules were excluded from seed-level statistical averaging. Table S7 summarizes the macro-averaged Wasserstein distances across the high-yield benchmark targets, and Figure S6 illustrates target-stratified distributions.

Table S7: Distribution shift magnitude measured via Wasserstein distance ($W_1$, Earth Mover's Distance) in natural metric units relative to experimental reference series across the five high-yield benchmark targets (CHK1, DPP4, ITK, PEPCK, TTK). Values report the mean $W_1$ across qualifying runs ($N \geq 10$ EYR molecules). Lower $W_1$ values indicate closer alignment with the reference distribution.

| **Model** | **QED** | **SA Score** | **MolSkill** | **STOPLIGHT** | **AiZynthFinder** |
| --- | --- | --- | --- | --- | --- |
| **A2C** | 0.11 | 0.43 | 6.8 | 0.11 | 0.11 |
| **AHC** | 0.12 | 0.40 | 6.4 | 0.11 | 0.10 |
| **PPO** | 0.11 | 0.45 | 6.5 | 0.10 | 0.11 |
| **PPOD** | 0.10 | 0.47 | 6.2 | 0.09 | 0.12 |
| **REINFORCE** | 0.09 | 0.38 | 6.3 | 0.10 | 0.10 |
| **REINVENT** | 0.09 | 0.38 | 6.3 | 0.10 | 0.10 |
| **LibINVENT** | 0.20 | 0.49 | 7.5 | 0.18 | 0.11 |
| **GenMol** | 0.12 | 0.60 | 5.2 | 0.09 | 0.14 |
| **InVirtuoGen** | 0.11 | 0.69 | 8.0 | 0.13 | 0.15 |

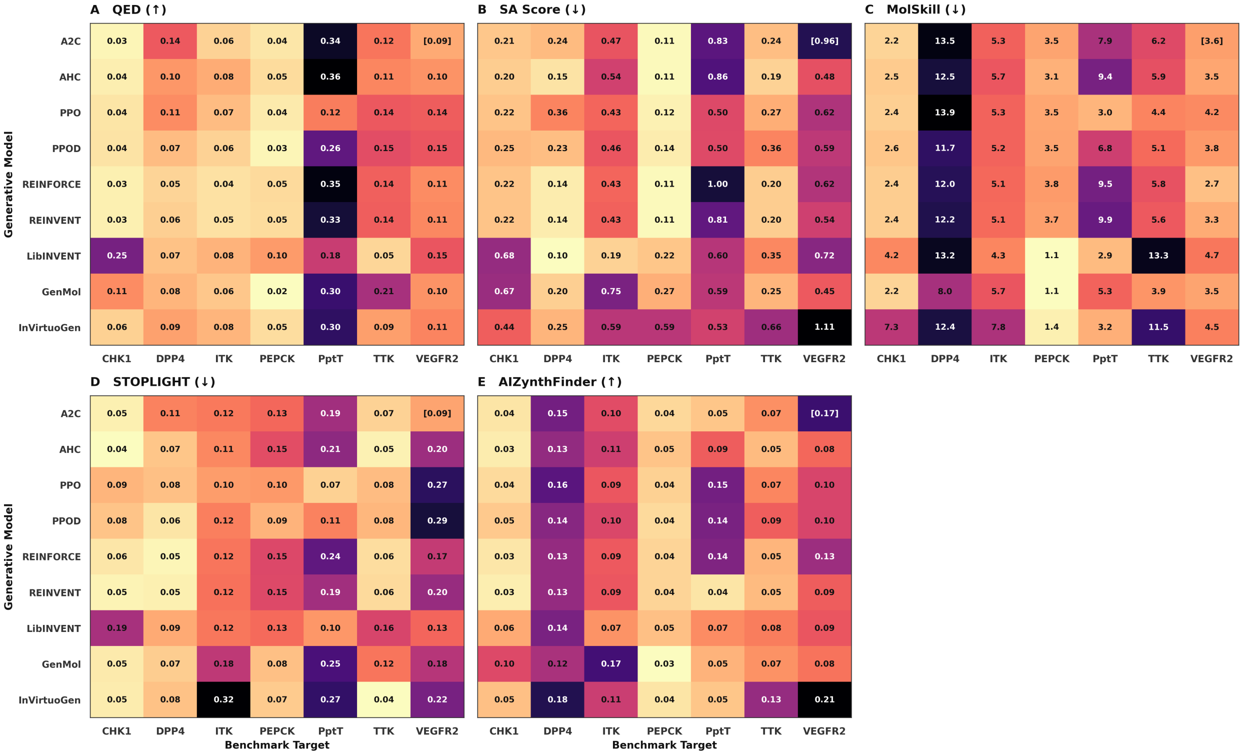


Figure S6: Task-by-task distribution shift magnitudes measured via the Wasserstein distance ($W_1$, Earth Mover's Distance) in natural metric units comparing generated EYR molecules against the experimental reference series across all seven benchmark targets and nine generative models. Panels display: (A) QED, (B) SA Score, (C) MolSkill, (D) STOPLIGHT, and (E) AiZynthFinder State Score. Darker purple shading denotes greater distributional divergence between generated and reference chemical series. Insufficient yield ($N < 10$) denoted in brackets.

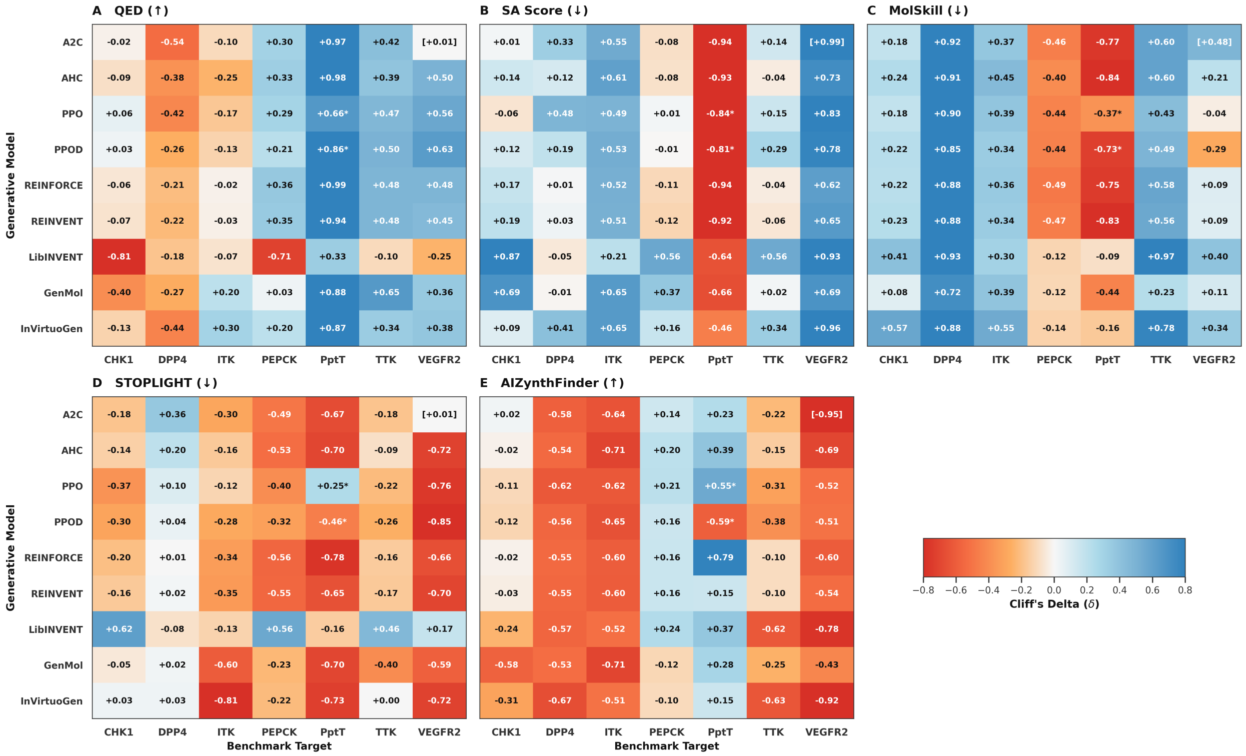


Figure S7: Task-by-task raw directional effect sizes (Cliff's Delta, $\delta \in [-1, 1]$) comparing generated molecules in the Effective Yield Rate (EYR) set against the experimental reference series across all seven benchmark targets and nine chemical language models. Panels display: (A) QED (↑), (B) Synthetic Accessibility (SA) Score (↓), (C) MolSkill Score (↓), (D) STOPLIGHT alert score (↓), and (E) AiZynthFinder State Score (↑). Raw $\delta$ measures stochastic dominance: positive values ($\delta > 0$, blue) indicate that generated molecules systematically score higher than the reference series, while negative values ($\delta < 0$, red) indicate lower scores. Favorable directions are metric-dependent: for desirable properties (QED and AiZynthFinder, ↑), positive $\delta$ is favorable (indicating enhanced drug-likeness and retrosynthetic feasibility); for penalty metrics (SA Score, MolSkill, and STOPLIGHT, ↓), negative $\delta$ is favorable (indicating lower synthetic complexity, lower chemist penalty, and fewer structural alerts). Asterisks ($*$) denote single qualifying replicates ($N \geq 10$ in only one replicate); brackets denote insufficient single-run yield ($N < 10$). Notably, LibINVENT exhibits severe quality penalties across all six ChEMBL-derived benchmarks, whereas on PptT all models achieve favorable QED relative to the lower drug-likeness reference series.

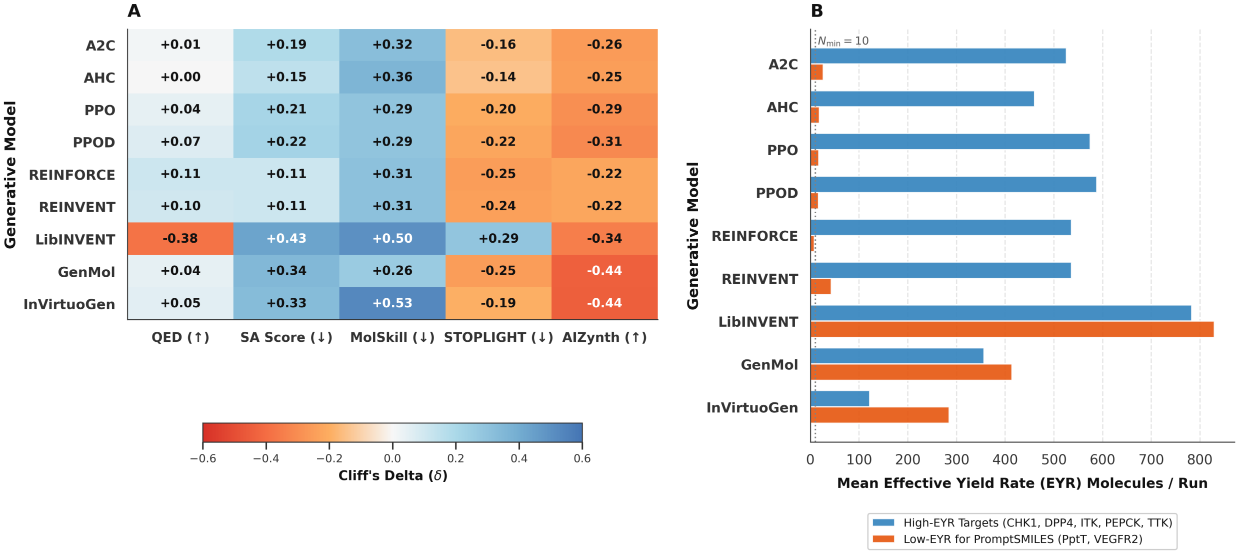


Figure S8: Supplementary chemical quality statistical comparisons. (A) Heatmap of macro-averaged raw Cliff's Delta ($\delta \in [-1, 1]$) comparing generated molecules against experimental reference series across the five orthogonal metrics for high-yield targets, providing a visual heatmap counterpart to the numerical effect sizes reported in Table 4. Blue shading indicates generated molecules score higher than reference ($\delta > 0$); red indicates lower scores ($\delta < 0$). Positive $\delta$ is favorable for QED and AiZynthFinder ($\uparrow$), whereas negative $\delta$ is favorable for penalty metrics (SA Score, MolSkill, and STOPLIGHT $\downarrow$). (B) Mean Effective Yield Rate (EYR) molecule yield per run for high-yield targets (blue) versus tasks with lower fragment-constrained yield in select models (orange; PptT and VEGFR2), highlighting sample size constraints arising from model prompt and fragment adherence prior to docking. For LibINVENT, strict truncation at 1,000 oracle proposals yields an average of 783 (high-yield) and 830 (PptT/VEGFR2) EYR molecules, corresponding to 78% and 83% EYR. Dotted vertical line indicates the $N_{\min} = 10$ threshold required for single-run statistical testing.

### Section S9. Molecular Weight and Lipophilicity Correlations across All Benchmarks

To complement the analysis in Section 4.5, Table S8 reports the complete set of rank, linear, and concordance correlation metrics across all seven MOCKDOCK benchmarks. For each target, we report the correlation between AutoDock-GPU docking scores and experimental bioactivity (pActivity), the baseline correlation between molecular weight (MW) and experimental bioactivity, and the resulting predictive advantage of docking ($\Delta\rho = \rho_{\text{Dock}} - \rho_{\text{MW}}$). In addition, we quantify the degree of intrinsic molecular weight bias by computing both Spearman ($\rho$) and Pearson ($r$) correlations between MW and docking score for the experimental reference series.

Figure S9 presents the full $7 \times 10$ panel grid of molecular weight versus normalized docking score for all seven benchmark targets across the experimental reference series and all nine evaluated generative models. Figure S10 presents the corresponding $7 \times 10$ panel grid for calculated lipophilicity (cLogP). Notably, while molecular weight tracks docking score across six of the seven targets (with PptT as the sole exception), calculated lipophilicity does not exhibit a consistent positive correlation across targets. For instance, lipophilicity correlates negatively with docking score on DPP4 ($r = -0.47, \rho = -0.48$) and PptT ($r = -0.39, \rho = -0.24$), displays weak correlation on PEPCK ($r = 0.30, \rho = 0.23$), and exhibits strong positive correlation on TTK ($r = 0.87, \rho = 0.73$) and VEGFR2 ($r = 0.83, \rho = 0.86$).

Table S8: Comprehensive correlation analysis of docking score, molecular weight (MW), and experimental bioactivity across the seven MOCKDOCK benchmarks. Reported metrics comprise Spearman rank ($\rho$), Pearson linear ($r$), and Kendall concordance ($\tau$) correlations. Correlations for $\rho_{\text{Dock}}$, $r_{\text{Dock}}$, and $\tau_{\text{Dock}}$ are computed from replicate-averaged AutoDock-GPU docking scores against experimental bioactivity across the reference series. MW Bias denotes the correlation between MW and AutoDock-GPU docking score in the reference series. The predictive advantage ($\Delta\rho = \rho_{\text{Dock}} - \rho_{\text{MW}}$) denotes the ranking gain of docking over the naive molecular weight baseline.

| **Target** | **PDB ID** | **# Cmpds** | **MW Bias** | | **Docking vs. pActivity** | | | **MW vs. pActivity** | | | **Advantage** |
|---|---|---|---|---|---|---|---|---|---|---|---|
| | | | $\rho_{\text{MW,Dock}}$ | $r_{\text{MW,Dock}}$ | $\rho_{\text{Dock}}$ | $r_{\text{Dock}}$ | $\tau_{\text{Dock}}$ | $\rho_{\text{MW}}$ | $r_{\text{MW}}$ | $\tau_{\text{MW}}$ | $\Delta\rho$ |
| CHK1 | 2R0U | 44 | 0.824 | 0.862 | 0.829 | 0.853 | 0.643 | 0.613 | 0.640 | 0.443 | **+0.216** |
| DPP4 | 2HHA | 36 | 0.758 | 0.767 | 0.891 | 0.902 | 0.726 | 0.827 | 0.845 | 0.642 | **+0.064** |
| ITK | 3QGW | 22 | 0.922 | 0.933 | 0.844 | 0.823 | 0.630 | 0.891 | 0.837 | 0.736 | -0.047 |
| PEPCK | 2GMV | 21 | 0.810 | 0.847 | 0.813 | 0.769 | 0.635 | 0.726 | 0.687 | 0.501 | **+0.086** |
| PptT | 8GKF | 60 | 0.204 | 0.232 | 0.742 | 0.789 | 0.523 | 0.035 | -0.041 | 0.057 | **+0.706** |
| TTK | 3WZJ | 25 | 0.815 | 0.931 | 0.771 | 0.881 | 0.580 | 0.852 | 0.917 | 0.689 | -0.082 |
| VEGFR2 | 3VHE | 24 | 0.857 | 0.822 | 0.870 | 0.873 | 0.674 | 0.750 | 0.764 | 0.547 | **+0.120** |

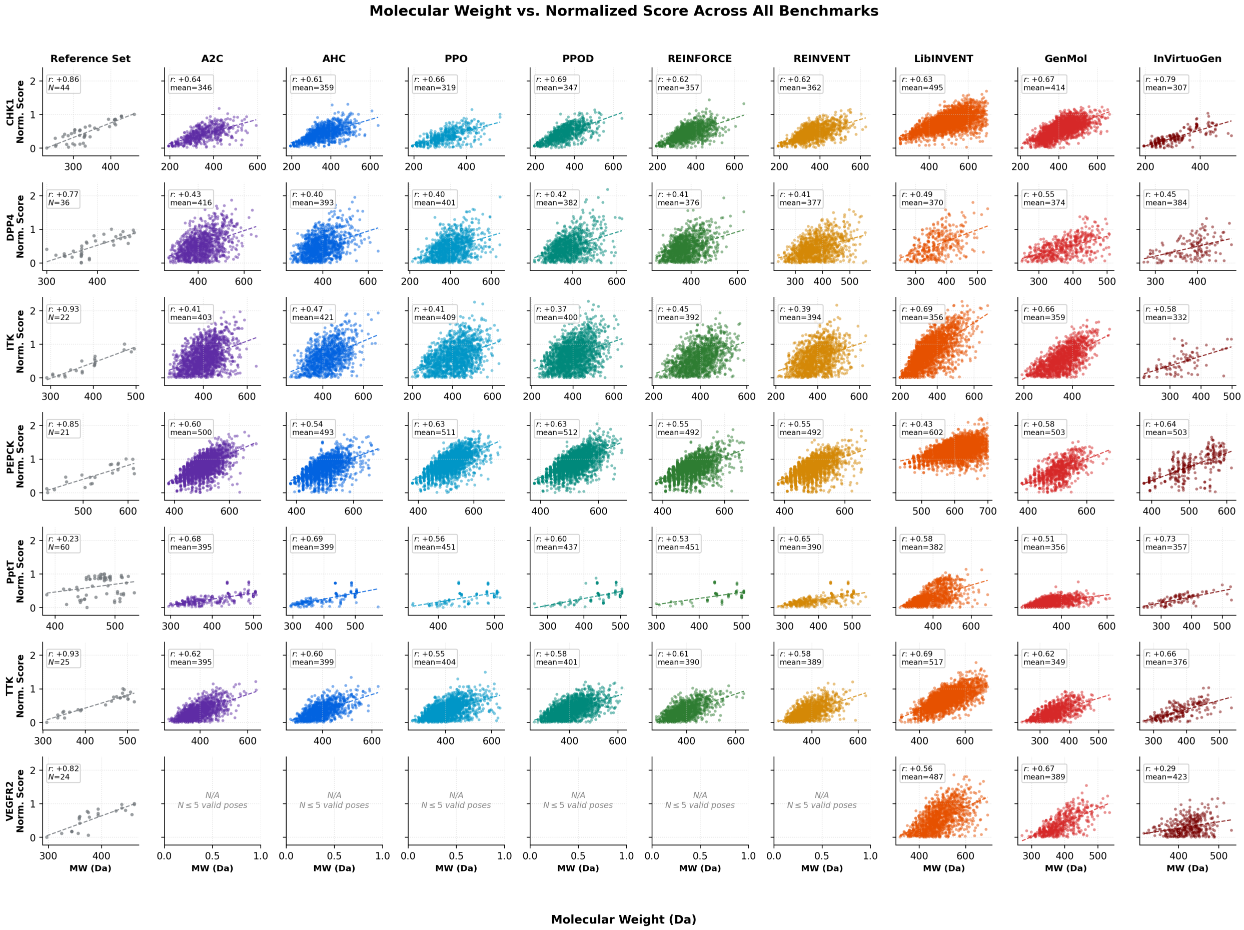


Figure S9: Molecular weight vs. normalized AutoDock-GPU docking score across all seven MOCK-DOCK benchmarks (rows) and nine generative models plus the experimental reference series (columns) for capped optimization runs (unclipped normalized scores are plotted). Dashed lines indicate linear regression fits ($r$ displayed in top-left inset) for cohorts with $> 5$ valid docked molecules. Cohorts with insufficient valid docked poses ($N \leq 5$) under fragment constraints are marked N/A.

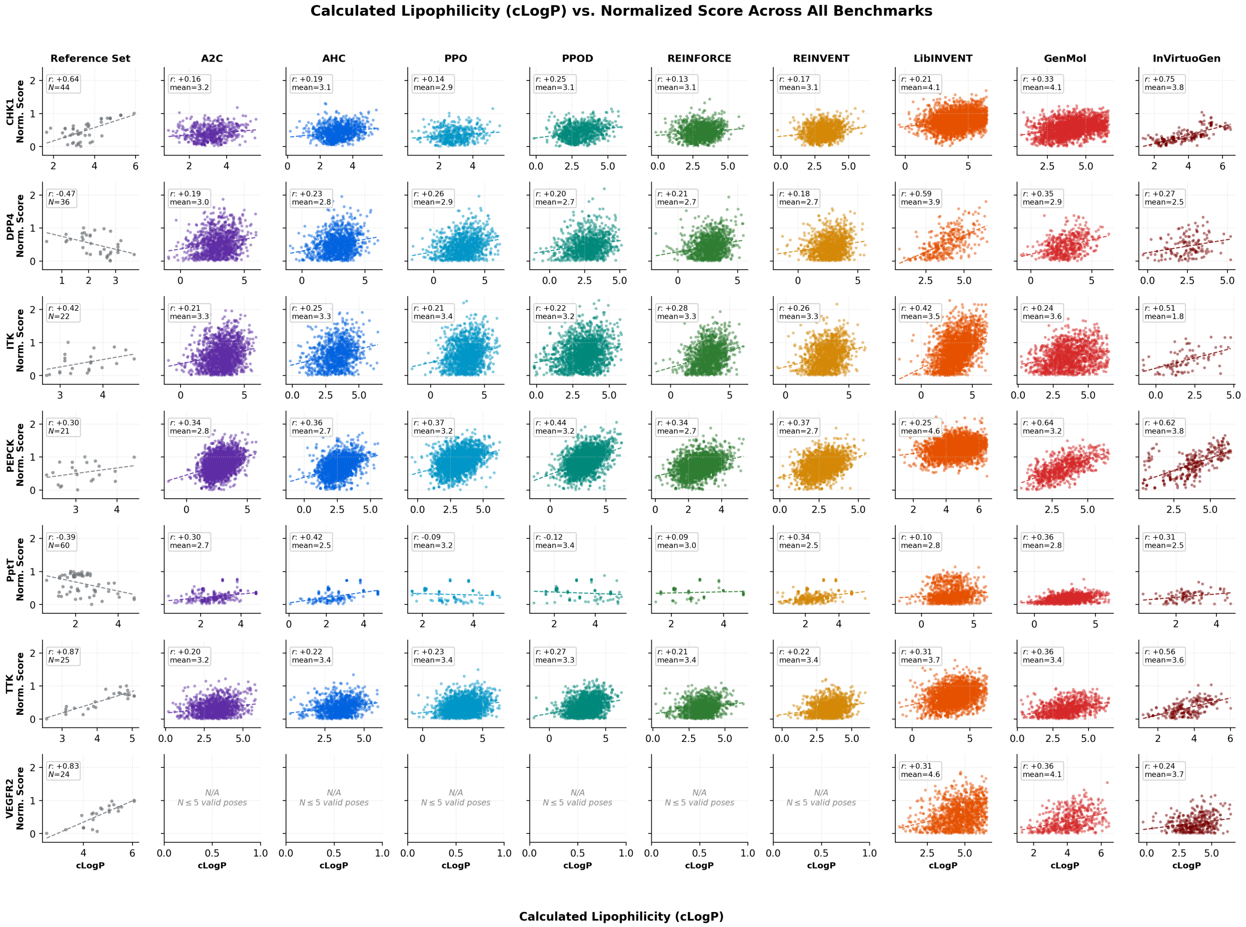


Figure S10: Calculated lipophilicity (cLogP) vs. normalized AutoDock-GPU docking score across all seven MOCKDOCK benchmarks (rows) and nine generative models plus the experimental reference series (columns) for capped optimization runs (unclipped normalized scores are plotted). In contrast to molecular weight, lipophilicity does not show uniform positive correlation with docking score across targets, displaying negative or weak correlation on DPP4, PptT, and PEPCK, and strong positive correlation on TTK and VEGFR2. Cohorts with insufficient valid docked poses ($N \leq 5$) are marked N/A.

#### Section S10. Structural Pose Constraint Ablation Details

To further characterize the effects of removing the crystallographic pose constraint, we analyzed target-level pass rates, top-scoring candidates, and optimization trajectories across all benchmark runs.

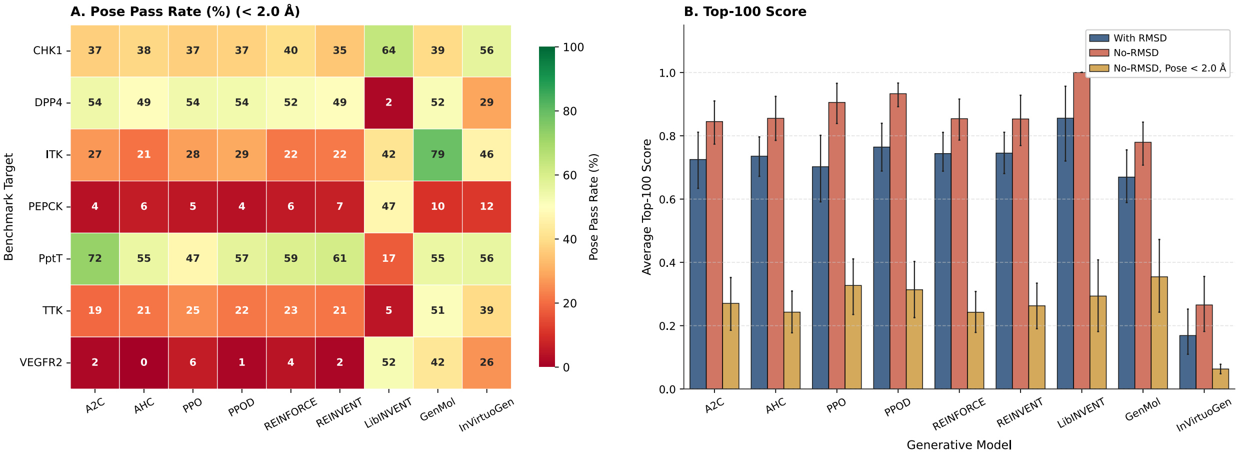


Figure S11: Target-level pass rates and score validation under the pose-constraint ablation. (A) Heatmap of All-EYR pose pass rate (%) ($\leq 2.0$ Å) across all seven benchmark targets and nine models. (B) Average Top-100 scores across high-yield targets, comparing With-RMSD (blue), unconstrained No-RMSD (coral), and post-hoc validated scores enforcing the 2.0 Å crystallographic threshold (gold; post-hoc validation of the unconstrained Top-100 without re-ranking, $\sim 0.30$; if unconstrained candidates are post-hoc filtered and re-ranked, Top-100 reaches 0.71 for LibINVENT, as noted in Section 4.6).

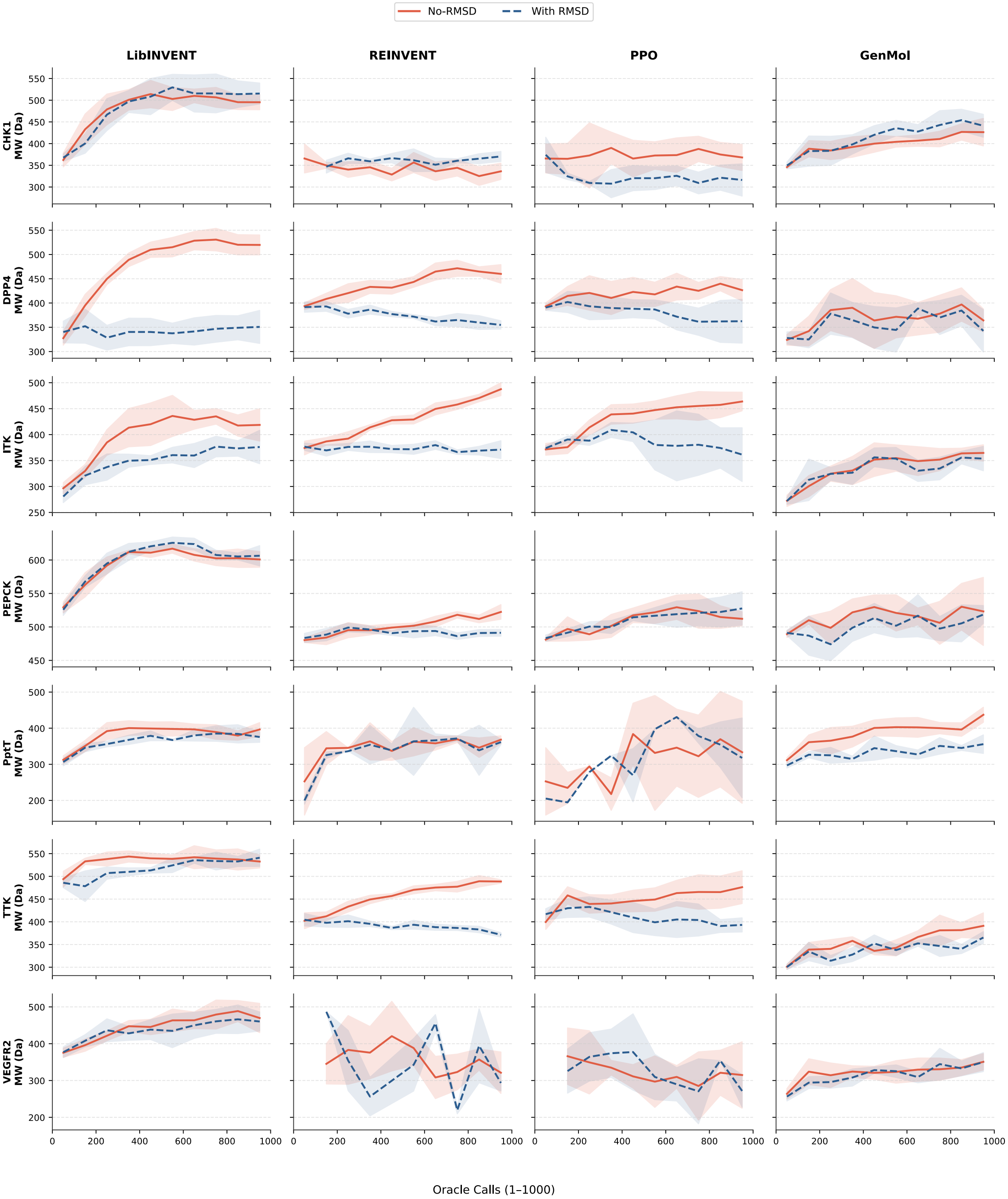


Figure S12: Optimization trajectories of molecular weight across all seven benchmark targets over the 1,000-oracle budget. Curves show binned means across 100-call intervals with shaded 95% confidence intervals across five independent replicates, comparing unconstrained (solid red lines) vs. constrained (dashed blue lines) runs across four representative architectures (LibINVENT, REINVENT, PPO, GenMol).

### Section S11. Software Specifications & Configuration Schema

#### Hardware Environment and Compute Resources

Initial data mining and screening (6,840 docking configurations) were executed on 40 CPU cores and 1 NVIDIA V100 GPU. Benchmark simulations, generative model sampling runs, and docking evaluations were performed on 2 CPU cores and 1 NVIDIA L40 GPU per run on the Longleaf high-performance computing cluster at the University of North Carolina at Chapel Hill (RHEL 9, CUDA 12.9).

#### Software Package Specifications

Table S9: Software specifications, versioning, and source repositories for core libraries, computational engines, and machine learning models utilized across MOCKDOCK.

| Software Package | Version / Commit | Source / Repository |
| --- | --- | --- |
| `mockdock` | 0.2.3 | `https://github.com/Popov-Lab-UNC/mockdock` |
| AutoDock-GPU | 1.6 (`128wi`) | `https://github.com/ccsb-scripps/AutoDock-GPU` |
| AutoGrid4 | 4.2.8 | `https://github.com/ccsb-scripps/AutoGrid` |
| Meeko | 0.7.1 | PyPI (`meeko`) |
| Reduce2 | 2025.12 | Conda (`cctbx-base`) |
| MolScrub | 0.2.2 | PyPI (`molscrub`) |
| ProDy | 2.4.1 | PyPI (`prody`) |
| RDKit | 2025.03.6 | PyPI (`rdkit`) |
| TorchRL | 0.11.1 | PyPI (`torchrl`) |
| TensorDict | 0.11.0 | PyPI (`tensordict`) |
| ACEGEN | commit `417b45f` | `https://github.com/acellera/acegen-open` |
| REINVENT4 / LibINVENT | v4.4 (commit `be8655d`) | `https://github.com/MolecularAI/REINVENT4` |
| GenMol | commit `add09fc` | `https://github.com/NVIDIA-Digital-Bio/genmol` |
| InVirtuoGen | commit `b50bb3a` | `https://github.com/invirtuolabs/InVirtuoGen_results` |
| AiZynthFinder | 4.0.0 (commit `21ff546`) | `https://github.com/MolecularAI/aizynthfinder` |
| MolSkill | 1.1 | PyPI (`molskill`) |
| STOPLIGHT | commit `ad354db` | `https://github.com/jimmyjbling/Stoplight` |

#### Annotated Benchmark Configuration Schema

Each benchmark task within MOCKDOCK is defined by a declarative TOML configuration file stored in `src/mockdock/configs/`. The schema defines all parameters required for automated data retrieval, fragment constraint enforcement, and score normalization:

- `benchmark_name` (*string*): Unique identifier for the benchmark target (e.g., `"CHK1"`).
- `structure_id` (*string*): Identifier for the receptor structure or Protein Data Bank accession code (e.g., `"2R0U"`), mapping to precalculated grid maps.
- `target_id` (*string*): ChEMBL target accession identifier (e.g., `"CHEMBL4630"`).
- `doc_id` (*string*): ChEMBL document/publication identifier corresponding to the experimental SAR series (e.g., `"CHEMBL1140535"`).
- `assay_id` (*string*): Primary ChEMBL bioactivity assay identifier (e.g., `"CHEMBL924433"`).

- `ligand_resname` (*string*): 3-letter residue name of the co-crystallized reference ligand in the PDB structure (e.g., `"M54"`).

- `fragment_smiles` (*string*): Canonical SMILES of the conserved Maximum Common Substructure (MCS) core fragment.

- `fragment_smiles_with_dummies` (*string*): Canonical SMILES containing explicit attachment dummy atoms (`[*]`), designating allowable substitution exit vectors for scaffold elaboration models such as LibINVENT.

- `require_fragment_match` (*boolean*): Enforces that all generated candidates must strictly contain the 2D MCS substructure; non-adherent molecules receive a score of 0.0.

- `require_pose_rmsd` (*boolean*): Enforces that the docked heavy atoms of the MCS fragment must pass the crystallographic RMSD filter ($\leq 2.0$ Å).

- `filter_during_optimization` (*boolean*): Whether basic medicinal chemistry filters (PAINS,[64] BMS,[65] and physicochemical criteria: molecular weight 100–700 Da, cLogP $\in [-3.0, 6.5]$, rotatable bonds $\leq 10$) are applied during scoring.

- `clip_reward_upper_bound` (*boolean*): Determines whether normalized scores are clipped at 1.0 or smoothly scaled to bound RL rewards.

- `low_score` (*float*): Worst (highest) docking energy (kcal/mol) observed across the reference series (score = 0.0).

- `high_score` (*float*): Best (lowest) docking energy (kcal/mol) observed across the reference series (score = 1.0).

- `rmsd_threshold` (*float*): Maximum allowable RMSD in Angstroms between docked MCS fragment atoms and crystal reference coordinates (default: 2.0).

Below is the complete configuration file for the CHK1 benchmark task (`CHK1.toml`):

```
benchmark_name = "CHK1"
structure_id = "2R0U"
target_id = "CHEMBL4630"
doc_id = "CHEMBL1140535"
assay_id = "CHEMBL924433"
ligand_resname = "M54"
fragment_smiles = "O=c1[nH]ccc2ccc3ccccc3c12"
fragment_smiles_with_dummies = "*c1ccc2c(*)c(*)c3c(*)c[nH]c(=O)c3c2c1"
require_fragment_match = true
require_pose_rmsd = true
filter_during_optimization = true
clip_reward_upper_bound = true
low_score = -6.44
high_score = -11.79
rmsd_threshold = 2.0
```
